# TERRA expression varies across zebrafish development and aging and triggers MDA5-dependent inflammation

**DOI:** 10.64898/2026.12.22.776208

**Authors:** Marta Andolfato, Miguel Godinho Ferreira, Claus M. Azzalin

## Abstract

Telomeric repeat-containing RNA (TERRA) helps maintain telomeres and shapes the cellular response to telomere dysfunction. How TERRA is regulated and what roles it plays in intact vertebrates remain largely unexplored. Here, we provide the first systematic molecular characterization of TERRA in zebrafish and establish a link between TERRA and inflammation at the organismal level. Zebrafish TERRA transcripts arise from multiple chromosome ends and contain UUAGGG repeats together with sequences from distinct classes of subtelomeric repeats. A substantial fraction of TERRA is polyadenylated and its abundance varies across developmental stages and adult tissues. TERRA transcript levels are increased in some organs of older zebrafish and in telomerase-deficient embryos with extremely short telomeres. Inducing TERRA transcription in larvae activates innate immune signaling and causes developmental abnormalities. Knockdown of the RNA sensor MDA5 suppresses inflammatory gene expression and reduces the severity of abnormalities. These findings establish zebrafish as a model for studying TERRA at the organismal level and suggest that increased TERRA production may link telomere dysfunction to inflammation through MDA5. Targeting the TERRA–MDA5 axis could attenuate inflammatory responses during aging and in patients with telomere maintenance disorders.

## INTRODUCTION

Telomeres protect the ends of linear eukaryotic chromosomes from being recognized and processed as DNA breaks (1). Telomeres consist of tandem DNA repeats (5ʹ-TTAGGG-3ʹ in vertebrates) that form a double-stranded (ds) tract ending in a single-stranded (ss), G-rich 3ʹ overhang. Telomere-associated proteins bind both the duplex tract and the overhang (1). Transcription of telomeric DNA gives rise to a family of RNAs collectively known as TERRA (2). TERRA is widely conserved among eukaryotes; however, its regulation and molecular features have been characterized most extensively in human, rodent and yeast cells (3–9). RNA polymerase II initiates TERRA transcription in the subtelomere, typically a few hundred base pairs upstream of the telomeric repeat tract, and transcribes toward the chromosome end. The resulting transcripts are heterogeneous in length and contain a subtelomere-specific sequence at their 5’ end, followed by a variable number of G-rich telomeric repeats (UUAGGG in vertebrates) (3,5,7). Human TERRA promoters have been mapped to most subtelomeres and contain CpG-rich tandem repeat arrays (10–14). TERRA carries a 5’ methyl cap and a fraction of it is 3’ polyadenylated. In humans, poly(A)+ TERRA is more stable and preferentially found in the soluble nucleoplasm, whereas the more abundant poly(A)- fraction is less stable and associates with chromatin (4,5,7,15–19).

TERRA participates in telomere maintenance and the response to telomere dysfunction (2,20). In several organisms, TERRA levels increase when telomere shorten or become uncapped (16,21–24) and, consistent with age-associated telomere shortening in humans, higher TERRA levels have been reported in older individuals (12). Once produced, TERRA can drive chromatin modifications at damaged chromosome ends and regulate telomerase-dependent elongation (16,25–29). TERRA can also hybridize with telomeric DNA to form RNA:DNA hybrids (R-loops), which drive recombination-based telomere maintenance in telomerase-negative cells that use the alternative lengthening of telomeres pathway (30–35). Human TERRA has been implicated in inflammatory and innate immune signaling. Extracellular vesicles enriched in TERRA stimulate inflammatory gene expression in recipient cells (36). During replicative crisis in checkpoint deficient fibroblasts, TERRA engages the innate immune sensor ZBP1 (Z-DNA-binding protein 1), activating MAVS (mitochondrial antiviral signaling protein)-dependent signaling and autophagic cell death (23). More recently, ZBP1 was shown to directly recognize G-quadruplex structures formed by TERRA and activate innate immune signaling and cell death also in human cancer cells (37).

Most mechanistic studies of TERRA have been conducted in cultured mammalian cells or in yeasts (2). How TERRA is regulated and what roles it plays in an intact vertebrate remain open questions. The zebrafish (*Danio rerio*) is well suited to address these questions because it combines genetic tractability with several features shared with human telomere biology (38). Zebrafish telomeres are in a length range comparable to those of humans and shorten with age at organ-specific rates, fastest in the gut where shortening triggers early tissue dysfunction (39–41). Telomerase-deficient zebrafish (*tert*−/−) have shorter telomeres and develop premature tissue aging in first generation adults, with more severe defects emerging during early development in the second generation (39,42). Telomere shortening in zebrafish produces an inflammatory environment that increases tumor incidence and remodels the immune microenvironment of tumors, and organ-restricted telomere shortening is sufficient to drive systemic inflammation (41,43,44). The innate immune adaptor STING (stimulator of interferon genes), a central component of the cGAS-STING DNA-sensing pathway, contributes to inflammation and premature aging in *tert*−/− zebrafish, linking telomere dysfunction to innate immune signaling *in vivo* (45). Hybridization-based assays have established that zebrafish produce TERRA (7,46) and although zebrafish lack an identifiable ZBP1 ortholog (47), RNA from repetitive elements can trigger inflammatory signaling through the cytosolic RIG-I-like receptors RIG-I (retinoic acid-inducible gene I) and MDA5 (melanoma differentiation-associated protein 5) (48,49).

## MATERIALS AND METHODS

### Zebrafish husbandry and zebrafish lines

Zebrafish (*Danio rerio*) were raised and maintained at 28.5 °C under a 14 h light/10 h dark cycle at the Aquatic Platform of GIMM and the Plateau d’Expérimentation sur les Vertébrés Aquatiques of IRCAN (PEMAV; approval no. A0608824). We used AB wild-type, *tert*^hu3430/hu3430^ (*tert*−/−; ZFIN ID: ZDB-GENO-131125-2) (39) and *sting1*^sa35634/sa35634^ (*sting*−/−; ZFIN ID: ZDB-ALT-160601-4021) (45) zebrafish lines. Mutant stocks were maintained as heterozygotes by outcrossing to AB wild-type fish. Experimental fish were obtained by crossing fish from these stocks (50). Most analyses were performed on larvae up to 5 days post-fertilization, limiting the use of older animals. All zebrafish experiments complied with applicable animal welfare legislation and are reported in accordance with the PREPARE guidelines. Work in Portugal was approved by the ORBEA (Animal Welfare Body) of GIMM and authorized by the Direção-Geral de Alimentação e Veterinária (DGAV; license no. 017725). Work in France was conducted under authorization from the French Ministry of Higher Education and Research (APAFIS no. 54137-2025022411304808 v3).

### Plasmid construction

To generate the promoter reporter plasmids, a fragment from 6q subtelomere was PCR-amplified from total genomic DNA using oligonucleotides #2591 and #2592 (Supplemental Table S1). The PCR product was cloned into the pJET 1.2 plasmid using the CloneJET PCR Cloning Kit (Thermo Fisher Scientific) and verified by Sanger sequencing. The plasmid was digested with *Xho*I and *BamH*I (New England Biolabs) and the insert was cloned into the FOX plasmid (kind gift from Leonor Saúde) in place of *foxj1a* promoter. To generate the VPTDB expression system, the *ubi* promoter was excised from the pENTR5’_ubi plasmid (Addgene plasmid #27320; kind gift from Leonard Zon) with *Xho*I and *BamH*I and inserted in the FOX plasmid in place of the *foxj1a* promoter. The obtained plasmid was linearized with *Nco*I (New England Biolabs) and a gene synthesized fragment (Integrated DNA Technologies), containing the VP64 domain and the DNA-binding domain of Teb1p, was cloned upstream of the GFP coding sequence, generating the VPTDB plasmid. For the TDB control plasmid, the VP64 sequence was removed by *Age*I (New England Biolabs) digestion and replaced with a gene fragment lacking VP64 (Integrated DNA Technologies).

### In vitro transcription and zebrafish injections

To generate Tol2 transposase mRNA, the pCS2FA-transposase plasmid (kind gift from Leonor Saúde) was linearized with *Not*I (New England Biolabs) and purified with Wizard SV Gel and PCR Clean-Up Kit (Promega). mRNA was synthesized using the mMESSAGE mMACHINE SP6 Transcription Kit (Thermo Fisher Scientific). *In vitro* transcribed mRNA was DNase-treated with TURBO DNase (Thermo Fisher Scientific) for 30 min at 37°C and purified with lithium chloride precipitation. RNA integrity was assessed on agarose gel. For reporter gene assay, one-cell stage embryos were microinjected with 1.4 nl of a mix containing 25 ng/µl synthesized transposase mRNA and 25–30 ng/µl plasmids, diluted with RNase-free water. For the VPTDB system, one-cell stage embryos were microinjected with 1.4 nl of a mix containing 12.5 ng/µl synthesized transposase mRNA and 3.0–3.5 ng/µl of GFP, TDB and VPTDB plasmids, diluted with RNase-free water. For survival analysis, all injected embryos regardless of phenotype were considered. For morpholino injections, 4 ng of standard control (Ctrl), *mda5*- or *rig-i*-targeting morpholinos were added to the mix. The *mda5* morpholino was designed for this study and the *rig-i* morpholino was validated in a previous report (49). Morpholinos were purchased from Gene Tools and their sequences are listed in Supplemental Table S1.

### RNA preparation and analysis

For RNA extraction, pools of at least 8 embryos were homogenized in TRIzol reagent (Invitrogen) followed by chloroform extraction and two DNase I (Qiagen) treatments. For adult tissues, fish were euthanized with tricaine (4000 ppm MS-222; Pharmaq) and dissected tissues were snap-frozen in liquid nitrogen. Tissues were homogenized with a syringe in TRIzol reagent, followed by a single chloroform extraction. The aqueous phase was mixed with 70% ethanol, loaded onto NucleoSpin RNA Column (NucleoSpin RNA Kit, Macherey-Nagel) and processed according to the manufacturer’s protocol, followed by an additional DNase I treatment. RNA concentration was measured using NanoDrop spectrophotometer (Thermo Fisher Scientific) and RNA integrity was assessed on agarose gel. For polyadenylation fractionation, 5 µg of total RNA were diluted in binding buffer (20 mM Tris–HCl, pH 7.5, 1 M LiCl, 2 mM EDTA), heated at 75°C for 4 min and placed on ice for 2 min. Samples were then incubated with oligo(dT)_25_ Magnetic Beads (New England Biolabs) at room temperature for 1 h on a rotating wheel. The flow-through, corresponding to poly(A)- fraction, was precipitated with ethanol and sodium acetate. Poly(A)+ RNA bound to the beads was washed three times for 5 min with wash buffer I (20 mM Tris–HCl, pH 7.5, 0.5 M LiCl, 2 mM EDTA) and once for 5 min with low salt buffer (20 mM Tris–HCl, pH 7.5, 0.2 M LiCl, 2mM EDTA). Beads were resuspended in elution buffer (10 mM Tris–HCl, pH 7.5) and heated at 80°C for 3 min, and supernatant, corresponding to poly(A)+ fraction, was collected. For RNase H experiments, 10 µg of total RNA were mixed with 625 nM 18S oligonucleotide (#2819, Supplemental Table S1) and 625 nM C-rich telomeric oligonucleotide (#18, Supplemental Table S1) or 625 nM 14-bp oligonucleotide (#2820, Supplemental Table S1). The mix was incubated at 65°C for 4 min and then at room temperature for 20 min. Ten units of RNase H (New England Biolabs) were added and digestion was carried out at 37°C for 1 h. For northern blot analysis, 5–10 µg of RNA were denatured in RNA loading buffer (15% formamide, 10% glycerol, 1.3% formaldehyde, 2 mM EDTA pH 8.0, 0.025% bromophenol blue) at 65°C for 7 min, electrophoresed in 1.2% agarose gels containing 0.7% formaldehyde and 150 ng/ml ethidium bromide (Sigma–Aldrich) in 1x FA buffer (20mM MOPS, 5 mM NaOAc, 1mM EDTA, pH 7). For northern blot analysis of adult tissues, RNA deriving from the same tissue of five different fish was combined to obtain enough material. RNA was blotted onto nylon membranes by capillary transfer and UV-crosslinked. Membranes were hybridized overnight at 50–60°C in Church buffer containing ^32^P-labeled probes. Total TERRA was detected with the C-rich telomeric probe described previously (3). The probe complementary to the 14-bp motif was generated by strand-specific radiolabeling of a *Xho*I-linearized pJET plasmid containing 8 tandem repeat copies of the 14-bp motif, using a specifically designed oligonucleotide as primer (#2709, Supplemental Table S1). 18S, 28S and *eef1α* were detected with 5’-end-labeled DNA oligonucleotides (#1587, #2908, #2543, respectively, Supplemental Table S1). Post-hybridization washes were performed twice in 2x SSC, 0.2% SDS for 20 min and once in 0.2–1x SSC, 0.2% SDS for 20 min at 50–60°C. Radioactive signals were detected using Typhoon IP imager (Amersham) and quantified using ImageJ software. Membranes were then stripped with boiling 0.1% SDS and re-hybridized with loading and fractionation control probes. For dot blot analysis, 1 µg RNA was denatured at 65°C for 7 min, dot-blotted onto nylon membrane and UV cross-linked. Hybridization and image acquisition were performed as for northern blotting. For TERRA RT-qPCR, 0.5–2 µg of total RNA was reverse transcribed with SuperScript IV reverse transcriptase (Thermo Fisher Scientific) according to the manufacturer’s instructions using 2.5 µM oligo d(T)_30_ for Poly(A) RT or 0.5 µM C-rich telomeric oligonucleotide together with 0.05 µM *eef1α* oligonucleotide for TERRA RT (#18 and #2543, respectively, Supplemental Table S1). For RT-qPCR of other markers, 2 µg RNA were reverse transcribed with SuperScript IV reverse transcriptase according to the manufacturer’s instructions using 10 ng/µl random primers (Thermo Fisher Scientific). Quantitative PCR was performed using SYBR Green Universal Master Mix (Thermo Fisher Scientific) and QuantStudio Real-Time PCR system (Thermo Fisher Scientific). PCR oligonucleotide pairs are listed in Supplemental Table S1. For relative quantification, *eef1α* values were used as normalized. For absolute TERRA quantification, standard curves were generated from plasmids containing subtelomeric fragments of specific chromosome ends.

### RNA sequencing (RNA-seq)

RNA-seq libraries were prepared with 100 ng of total RNA with Zymo-Seq RiboFree Total RNA Library Kit (Zymo Research) and sequenced on an Illumina NextSeq 2000 system (100 bp paired-end). Library production and sequencing were performed by the Genomics Platform of GIMM. Read quality was assessed with FastQC and fastp. Reads were aligned to the zebrafish genome GRCz13ab (GenBank accession GCA_052040795.2) using STAR aligner default parameters. Differential gene expression was performed with R package DESeq2. Genes with a Benjamini-Hochberg-adjusted *p*-value (*p*-adj) ≤0.05 and log_2_[fold change] >1 were considered differentially expressed. Over-representation analysis of GO Biological Process terms was performed with R package clusterProfiler, using zebrafish annotation package org.Dr.eg.db. Terms and gene sets with a p-adj ≤0.05 were considered significant. Plots were generated with R package ggplot2 and enrichplot. For transposable element (TE) analysis, reads were realigned to GRCz13ab with STAR, allowing up to 100 alignments per read to retain multi-mapping reads. Reads mapping to genes and TE were counted with TEcount from TEtranscripts package. Differential TE expression was performed with DESeq2. TE subfamilies with a p-adj ≤0.05 and log_2_[fold change] >1 were considered differentially expressed. All RNA-seq data have been deposited in the NCBI Gene Expression Omnibus (GEO) under accession number GSE361532.

### Genomic DNA preparation and analysis

Genomic DNA was isolated from pools of at least 10 embryos or individual adult tissues with QIAmp DNA Kit (QIAGEN) according to the manufacturer’s instructions. For Southern blotting, DNA was digested with *Ase*I (New England Biolabs) at 37°C overnight, separated on 0.6% agarose gel in 0.5x TBE buffer, blotted onto nylon membranes by capillary transfer and UV cross-linked. Membranes were hybridized overnight at 50°C in Church buffer with the telomeric probe as for northern blotting. Post-hybridization washes were performed twice in 2x SSC, 0.5% SDS for 30 min and once in 1x SSC, 0.5% SDS for 30 min at 50°C. After radioactive image acquisition with Typhoon IP imager, membranes were stripped with boiling 0.1% SDS and re-hybridized at 50°C with the 14-bp motif probe as for northern blotting. Post-hybridization washes were performed twice in 2x SSC, 0.2% SDS for 30 min and once in 0.5x SSC, 0.2% SDS for 30 min at 50°C. For TRF analysis, genomic DNA was digested with *Hinf*I and *Rsa*I (New England Biolabs) at 37°C overnight and separated on gel as above. Gels were dried and incubated at room temperature in denaturation solution (1.5 M NaCl, 0.5 M NaOH) for 45 min, followed by neutralization solution (0.5 M Tris-HCl, pH 7.5, 3 M NaCl) for 20 min. Hybridization with the C-rich telomeric probe and image acquisition were performed as above.

### Oxford Nanopore sequencing of telomeres (Telo-seq)

Telomeres were sequenced according to the Oxford Nanopore Telo-seq protocol using 3 µg of genomic DNA as input. Barcoded telomere adapters were pre-annealed to their matching splint oligonucleotides and ligated to genomic DNA with Salt-T4 DNA ligase (New England Biolabs) at 35°C for 16 h. After ligation, DNA was dA-tailed with Klenow (New England Biolabs). Following a 0.5x AMPure XP (Beckman Coulter) clean-up, barcoded samples were pooled, re-annealed to the splint mix at 50°C and purified again. The pooled library was ligated to the Native Adapter with Salt-T4 DNA ligase, purified with AMPure XP beads and loaded on PromethION flow cell. Sequencing runs were performed up to 72 h with super-accurate basecalling and mean Q score >10. Library production and sequencing were performed by the Genomics Platform of GIMM. Telomeric reads were isolated and analyzed using TARPON (51). Reads containing at least five telomeric repeats whose first 150 bp were not predominantly telomeric were retained and considered as putative telomeric reads. Data were visualized in R using custom scripts. All Telo-seq data have been deposited in the NCBI Sequence Read Archive (SRA) under accession number PRJNA1581716.

### Protein preparation and western blotting

For protein extraction, pools of at least 5 embryos were homogenized in RIPA buffer (150 mM NaCl, 1% Triton X-100, 0.5% sodium deoxycholate, 50 mM Tris, pH 8.0, protease inhibitor) and kept on ice for 30 min. Samples were centrifuged for 10 min at 4°C at 17000 rcf and supernatant was collected. Protein concentration was assessed with Bradford reagent (NZYtech) using bovine serum albumin (BSA, Sigma-Aldrich) as standard. 30–50 µg of proteins were mixed with SDS loading buffer (50 mM Tris-HCl, pH 6.8, 2% SDS, 6% glycerol, 0.005% bromophenol blue, 1% β-mercaptoethanol), denatured at 95°C for 5 min and separated on 14% polyacrylamide gel. Proteins were transferred onto nitrocellulose membrane using a Trans-Blot SD Semi-Dry Transfer Cell apparatus (Bio-Rad). Membranes were incubated at room temperature for 1 h in blocking solution (5% milk or in 5% BSA in 1x PBS with 0.1% Tween-20) and incubated overnight at 4°C with primary antibodies diluted in blocking solution. After three washes of 30 min each in 1x PBS, 0.1% Tween-20, membranes were incubated for 1 h with HRP-conjugated antibodies diluted in blocking solution and washed as before. Primary antibodies used were a rabbit polyclonal anti-γH2AX (GeneTex, GTX127342, 1:500) and a mouse monoclonal anti-β-actin (Santa Cruz Biotechnology, sc-47778, 1:2000). Signal detection was done using the ECL detection reagents (Cytiva) and iBright FL1500 Imager (Thermo Fisher Scientific).

### RNA fluorescence in situ hybridization (RNA FISH)

Embryos were sacrificed with tricaine and fixed for 48 h in 4% paraformaldehyde (PFA) in 1x PBS. Whole embryos were paraffin-embedded and cut into 5 µm longitudinal sections by the Histopathology Platform of GIMM. Sections were deparaffinized and rehydrated through a xylene and graded ethanol series and rinsed in ice-cold 1x PBS. Sections were permeabilized for 10 min on ice in CSK buffer (100 mM NaCl, 300 mM sucrose, 3 mM MgCl2, 10mM PIPES pH 7.0, 0.5% Triton X-100) supplemented with 10 mM vanadyl ribonucleoside complex (VRC, New England Biolabs). After rinsing in PBS 1x, sections were fixed in 4% PFA in 1x PBS for 10 min at room temperature and permeabilized again in CSK buffer with VRC for 10 min at RT. As control for RNA specificity, sections were incubated for 3 h at 37°C with 50 µg/ml RNase A (NZYtech) and 0.05 U/µl RNase H (NZYTech) in RNase H buffer. Control sections were incubated in the same buffer without enzymes. Sections were washed twice in 1x PBS, dehydrated through an ethanol series (70%, 90%, 100%) and air-dried. Sections were hybridized overnight at room temperature with 100 nM Cy3-labelled C-rich telomeric PNA probe (Panagene) in hybridization solution (50% formamide, 10% dextran sulfate, 2 mg/ml BSA and 2x SSC). After hybridization, sections were rinsed in 2x SSC, washed twice for 15 min in 50% formamide in 2x SSC at 39°C, twice for 15 min in 2x SSC at 39°C and twice for 10 min in 2x SSC at room temperature. Sections were incubated with 1 µg/ml DAPI (Sigma–Aldrich) in 1x PBS, rinsed in 1x PBS rinse and mounted in vectashield (Vector laboratories). Images were acquired at the Bioimaging Platform of GIMM with Zeiss LSM 880 with Airyscan using a 63x/1.4 NA oil DIC M27 Plan-Apochromate objective and analyzed in QuPath, using maximum-intensity projections. Regions of interest were outlined manually, and nuclei were segmented from the DAPI channel with the StarDist extension. Mean RNA FISH signal intensity was then measured for each nucleus.

### Indirect immunofluorescence (IF)

Embryos sections were prepared as for RNA FISH by the Histopathology Platform of GIMM. Sections were deparaffinized and rehydrated with PT Link (Agilent), followed by an antigen retrieval step in EnVision FLEX Target Retrieval Solution Low pH (Agilent) at 95°C for 20 min. Sections were rinsed in water and fixed for 1 h at room temperature in blocking solution (0.25% BSA, 0.3% Triton X-100 in 1x PBS). Sections were incubated overnight at 4°C with primary antibody diluted in blocking solution, washed three times for 10 min in 1x PBS and incubated overnight at 4°C with secondary antibody diluted in blocking solution. After 1x PBS washes, sections were incubated with 1 µg/ml DAPI in 1x PBS, rinsed in 1x PBS rinse and mounted in vectashield. Images were acquired at the Bioimaging Platform of GIMM with Zeiss LSM 980 with Airyscan using a 63x/1.4 NA oil DIC Plan-Apochromate objective and analyzed in ImageJ. The numbers of γH2AX-positive cells were counted manually.

### Annotation of chromosome ends

The last 500 kb of each chromosome end from the GRCz13ab assembly were inspected in Integrative Genomics Viewer and repeat structure was visualized with a custom R script. Telomeric arrays were defined as at least 4 exact TTAGGG units separated by less than 30 bp. 16/15/14 tracts were defined as at least 2 repeats, each with at most one mismatch, separated by less than 50 bp. Both telomeric and 16/15/14 repeats were masked, and the chromosome ends were scanned for other tandem repeats. In each 2-kb window, identical 12-mers that recurred at the same distance indicated a tandem repeat, and this distance was taken as its period. Starting from one copy of this length, the array was extended copy by copy in both directions. A new copy was accepted when it aligned to its neighbor at ≥85% identity. One divergent copy was allowed if the copy after met the threshold. Arrays needed at least 2 copies and were classified as short (around 830 bp) or long (≥1 kb). Arrays whose copies were themselves made of shorter tandem repeats were discarded. For each chromosome end, the first *Ase*I cut site from the telomere was recorded.

### Statistical analysis

Statistical analysis was performed in GraphPad Prism. For direct comparison of two groups, an unpaired two-tailed Student’s t-test was performed. For comparison of groups with two or more factors, an ordinary one- or two-way analysis of variance (ANOVA) was used.

## RESULTS

### TERRA is expressed during early zebrafish development and in adult tissues

To analyze TERRA expression in zebrafish, we extracted total RNA from pooled larvae at 1–5 days post-fertilization (dpf) and analyzed it by northern blotting using a radiolabeled probe complementary to UUAGGG repeats (telomeric probe). TERRA was readily detected at all stages examined and it appeared as a broad smear extending from the wells to below the 18S rRNA band (Fig. 1A). TERRA levels were highest at 1 dpf and remained at approximately half that level from 2 to 5 dpf (Fig. 1A). RNase A treatment abolished the hybridization signal, confirming that it arose from RNA (Fig. 1A). We then separated total RNA from 1–5 dpf embryo pools into poly(A)- and poly(A)+ fractions by oligo(dT) affinity purification and visualized TERRA in both fractions by northern blotting. TERRA showed similar size distributions in the two fractions and the poly(A)- fraction accounted for approximately 50– 60% of the total TERRA signal across the stages examined (Fig. 1B). We verified efficient fractionation by re-probing the same membranes for 18S rRNA and *eef1α* mRNA, which served as poly(A)- and poly(A)+ controls, respectively (Fig. 1B). We next analyzed RNA from organs of middle-aged 18-month-old zebrafish. As in the developmental samples, TERRA appeared as a broad smear (Fig.1C). TERRA levels were highest in the brain and eye and were approximately half as high in the other organs examined (Fig. 1C).

**Figure 1.**
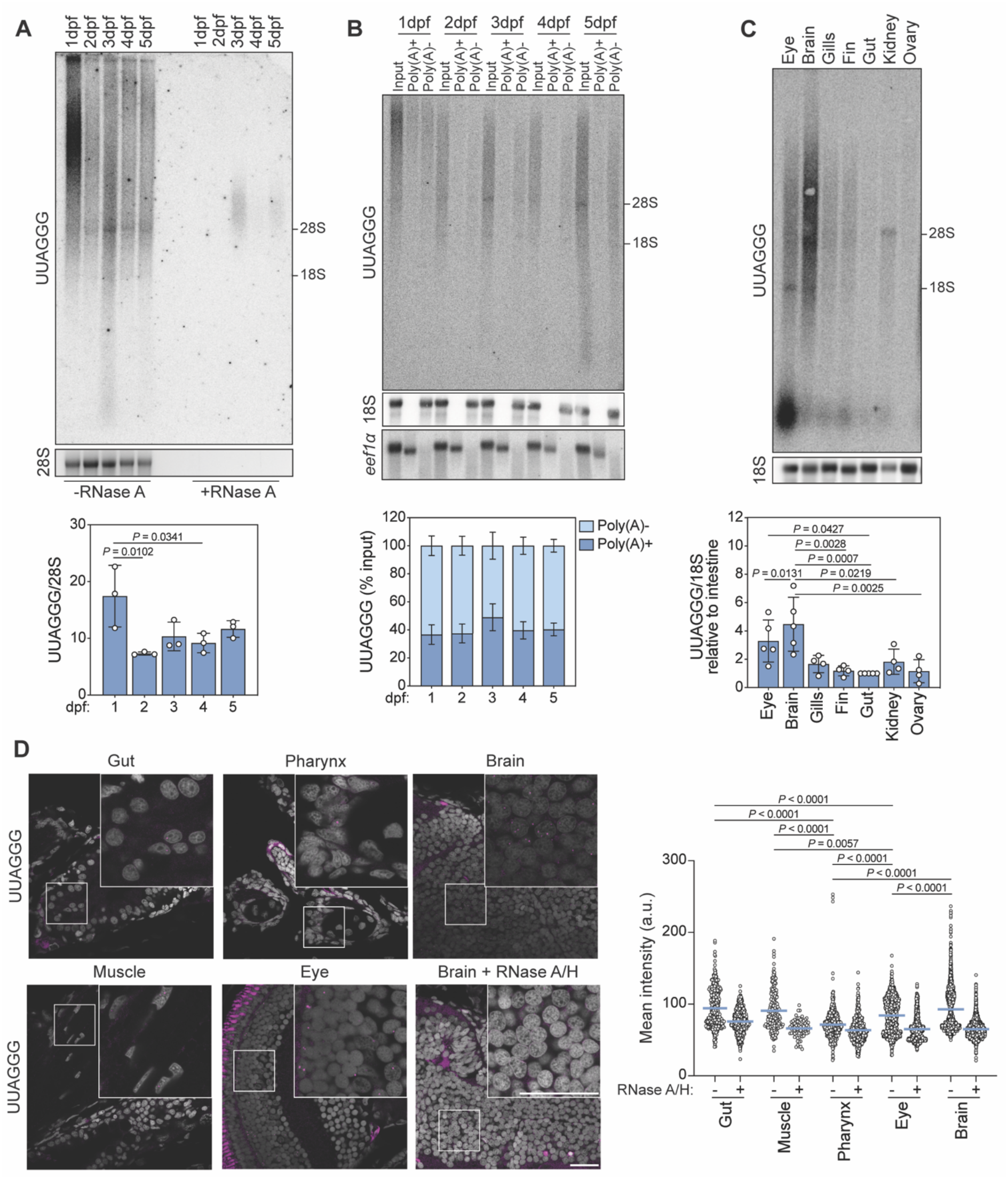
TERRA expression varies across developmental stages and adult tissues. (**A**) Northern blot analysis of TERRA UUAGGG repeats using total RNA from pooled 1–5 dpf embryos. RNase A-treated samples were included to confirm signal specificity. The positions of the 28S and 18S rRNAs are indicated. The graph shows quantification of TERRA levels normalized to ethidium bromide-stained 28S rRNA. Bars and error bars are means and SDs from three independent experiments. At least 50 embryos were collected per time point in each experiment. (**B**) Northern blot analysis of TERRA polyadenylation in 1–5dpf embryos. The positions of the 28S and 18S rRNAs are indicated. The same membrane was stripped and re-probed to detect the poly(A)- 18S rRNA and the poly(A)+ *eef1α* mRNA to control for loading and fractionation efficiency. The graph shows the quantification of TERRA UUAGGG repeats in poly(A)- and poly(A)+ fractions as fractions of the corresponding input. Bars and error bars are means and SDs from two or three independent experiments. Each dot represents an independent experiment. (**C**) Northern blot analysis of TERRA UUAGGG repeats using total RNA from tissues of 18-month-old zebrafish. In each experiment, RNA from the same tissue of five animals was pooled. The positions of the 28S and 18S rRNAs are indicated. The same membrane was stripped and re-probed to detect the 18S rRNA to control for loading. The graph shows quantification of TERRA levels, normalized to the 18S rRNA and expressed relative to intestine levels. Bars and error bars are means and SDs from four or five independent experiments. Each dot represents an independent experiment. (**D**) Representative images of RNA FISH performed on 5 dpf embryos to detect TERRA (magenta). DNA was counterstained with DAPI (grey). RNase A/H-treated samples were included to confirm signal specificity. Scalebar: 20 µm. The graph shows quantification of the mean intensity of RNA FISH signal from two independent experiments. Signal was significantly reduced in all RNase A/H-treated samples compared to untreated samples (*p*-value < 0.0001). 5 embryos were analyzed per tissue in each experiment. Each dot represents a nucleus. At least 52 nuclei were analyzed in each experiment. Statistical significance was determined by one-way ANOVA test throughout the figure. The complete *p*-value list is provided in Supplemental Table S5.

We then performed RNA FISH on 5 dpf larvae using a fluorescently labeled PNA probe complementary to UUAGGG repeats. In all tissues examined, TERRA appeared as discrete nuclear foci, often located near the nuclear periphery (Fig. 1D). TERRA signal intensity was highest in the brain (Fig. 1D), paralleling the high TERRA levels observed in the adult brain by northern blotting (Fig. 1C). RNase A/H treatment markedly reduced the intensity of the foci, indicating that most of the signal was RNA-derived (Fig. 1D). The residual signal could correspond to RNase-resistant TERRA species or ss telomeric DNA including G-overhangs.

### Zebrafish subtelomeres contain distinct classes of repeat sequences

The organization of zebrafish subtelomeres, where TERRA transcription is expected to start, is poorly characterized. To define the architecture of zebrafish chromosome ends and guide the design of chromosome end-specific assays for TERRA, we analyzed the terminal 500 kilobases (kb) of each of the 50 zebrafish chromosome arms in the GRCz13ab reference genome assembly. In addition to the canonical TTAGGG telomeric repeats, we identified a family of short tandem repeats comprising closely related 16-, 15- or 14-bp units at 13, 3 and 31 chromosome ends, respectively (Fig. 2, Supplemental Fig. 1A,B and Supplemental Table S2). We collectively refer to these variants as 16/15/14 repeats. The 16/15/14 repeat tracts generally shared the same orientation relative to the telomeric repeats. At four chromosome ends (5p, 12p, 14p and 19p), the tracts were oriented in the opposite direction (Fig. 2), suggesting that these subtelomeric regions may have undergone rearrangements.

**Figure 2.**
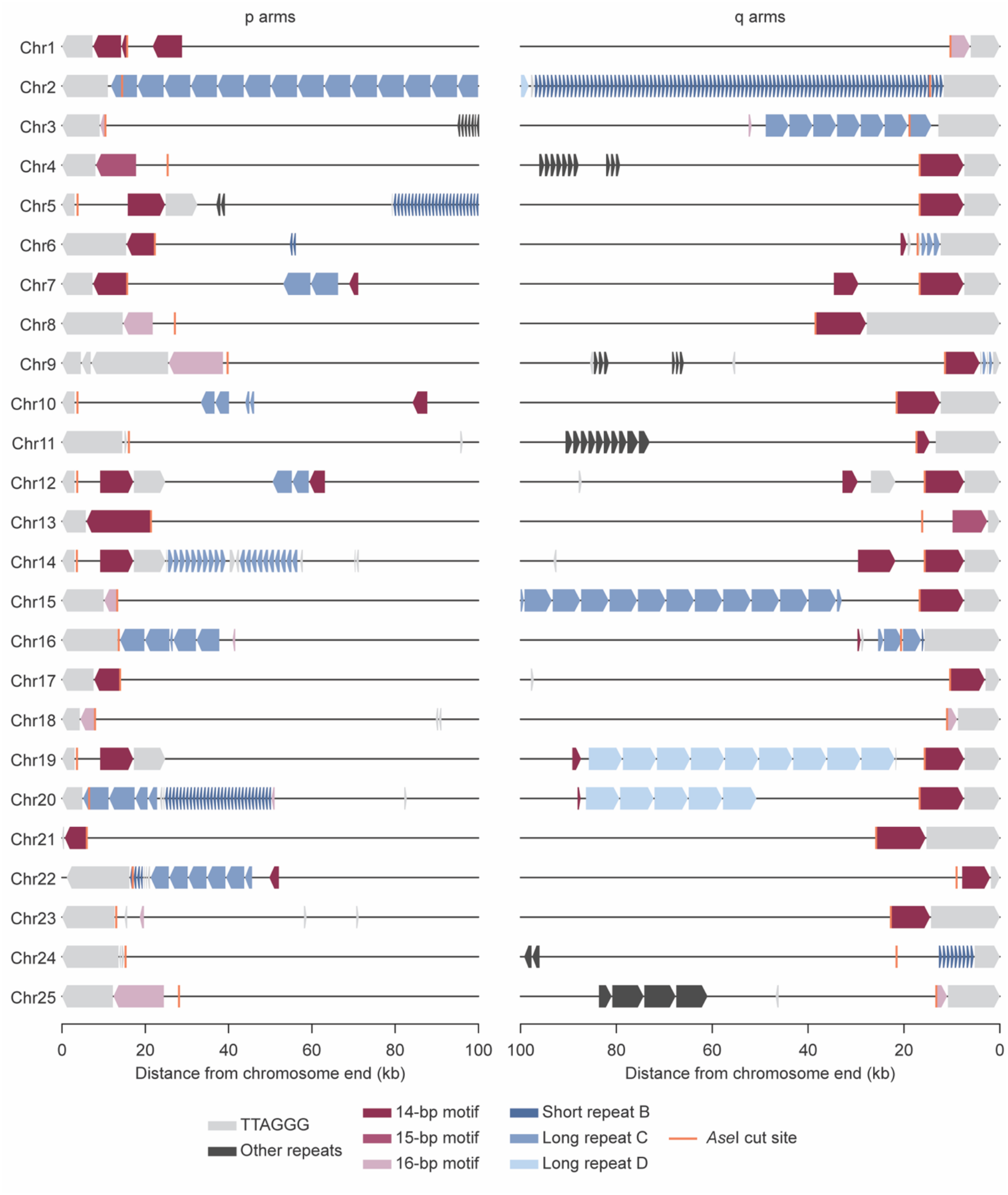
Zebrafish subtelomeres contain distinct families of repeats in the GRCz13ab genome assembly. Schematic representation of the different repeats identified based on the analysis of the last 500 kb of each zebrafish chromosome end. For clarity, only the last 100 kb are shown. Short and long arms are indicated by p and q, respectively. The position of different repeat classes and the first *Ase*I cut sites from each chromosome end are indicated. Other repeats (dark grey) represent repeats that show no similarity with other units on other chromosome ends.

To validate the physical association of 16/15/14 repeats with telomeres, we performed Southern blotting on genomic DNA isolated from the fins of 8-month-old wild-type (wt) fish, telomerase-deficient *tert*−/− mutants and their *tert*+/+ siblings. We digested the DNA with the six-base cutter *Ase*I, which was expected to generate terminal fragments that often retain both the telomeric and 16/15/14 repeat tracts (Fig. 2), and hybridized the blots with a radiolabeled telomeric probe or a probe complementary to the 14-bp motif. Given the extensive sequence similarity among the three motifs (Supplemental Fig. 1B), the 14-bp probe should readily hybridize to the 15- and 16-bp variants as well, and we therefore refer to it as the 16/15/14 probe. As expected (39), the telomeric smear shifted toward smaller fragments in *tert*−/− mutants relative to both wt groups. The smear detected with the 16/15/14 repeat probe showed a similar shift (Supplemental Fig. 1C), confirming the frequent occurrence of both repeat tracts on the same terminal restriction fragments. The 16/15/14 repeat probe also detected discrete bands whose size was not altered in the *tert*−/− samples (Supplemental Fig. 1C); those bands, likely represent 16/15/14 repeat arrays separated from the terminal TTAGGG tracts by restriction digestion.

Analysis of the GRCz13ab reference genome also revealed larger subtelomeric repeat elements. Based on the composition and arrangement of these repeats and the 16/15/14 repeats, we grouped the 50 chromosome ends into 4 types dubbed A–D and two additional group types with mixed repeat composition (Fig. 2 and Supplemental Table S3). Type A was the most common, accounting for 31 of the 50 ends. At all type A ends except 11p and 24p, a tract of 16/15/14 repeats lay immediately adjacent to the terminal TTAGGG array (Fig. 2 and Supplemental Table S3). The two type B ends contained a conserved repetitive element of approximately 830 bp. This element laid roughly 45 kb from the terminal TTAGGG tract at 5p and directly abutted it at 24q subtelomeres (Fig. 2 and Supplemental Table S3). The 12 type C ends contained larger repeat blocks that shared consensus sequences and ranged from approximately 1.1 kb at 9q to 6.7 kb at 7p. At all type C ends except 14p, these blocks lay immediately distal to a block of 16- or 14-bp repeats (Fig. 2 and Supplemental Table S3). The two type D ends had a similar structural organization, but their repeat blocks shared no sequence similarity with those of type C (Fig. 2 and Supplemental Table S3). The three ends with mixed repeat composition carried the short type B element together with a longer block of either type C or type D (Fig. 2 and Supplemental Table S3).

### Zebrafish TERRA is transcribed from multiple chromosome end types

To determine whether the 16/15/14 repeats act as TERRA promoters or form part of the transcripts themselves, we tested their ability to drive transcription in reporter assays. We cloned 8 or 21 copies of the 14-bp motif upstream of a GFP cDNA in a Tol2-based plasmid and injected each construct into wt zebrafish embryos at the one-cell stage (Supplemental Fig. 1D). A plasmid expressing GFP under the control of the *foxj1a* promoter (FOX plasmid) was used as a positive control. None of the embryos injected with the 8- or 21-repeat plasmids expressed GFP, whereas more than half of embryos injected with the FOX plasmid did (Supplemental Fig. 1E), indicating that the 14-bp repeats lack detectable promoter activity under the conditions tested.

We then performed northern blotting on total RNA from zebrafish at 1–5 dpf using the 16/15/14 repeats probe. At all stages examined, the probe detected a broad smear whose intensity was highest at 1 dpf and remained at approximately half that level from 2 to 5 dpf (Fig. 3A,B). This pattern closely resembled the one observed with the telomeric probe (Fig. 1A). We then incubated total RNA from 5 dpf larvae with either a DNA oligonucleotide complementary to three copies of the 14-bp repeat (14-bp oligonucleotide) or a (CCCTAA)₅ DNA oligonucleotide (telomeric oligonucleotide) and treated the samples with RNase H, which cleaves the RNA strand of RNA:DNA hybrids. An oligonucleotide targeting the 18S rRNA served as a digestion control. Digestion products were analyzed by northern blotting with the telomeric probe. As expected, RNase H treatment in the presence of the telomeric oligonucleotide substantially reduced the UUAGGG signal and most of the remaining signal migrated near the bottom of the gel (Fig. 3C). In the presence of the 14-bp oligonucleotide, the telomeric signal shifted consistently toward lower molecular weights, as quantified by densitometry (Fig. 3C,D). Validating the assay, 18S rRNA was shortened in the samples incubated with the 18S oligonucleotide (Fig. 3C).

**Figure 3.**
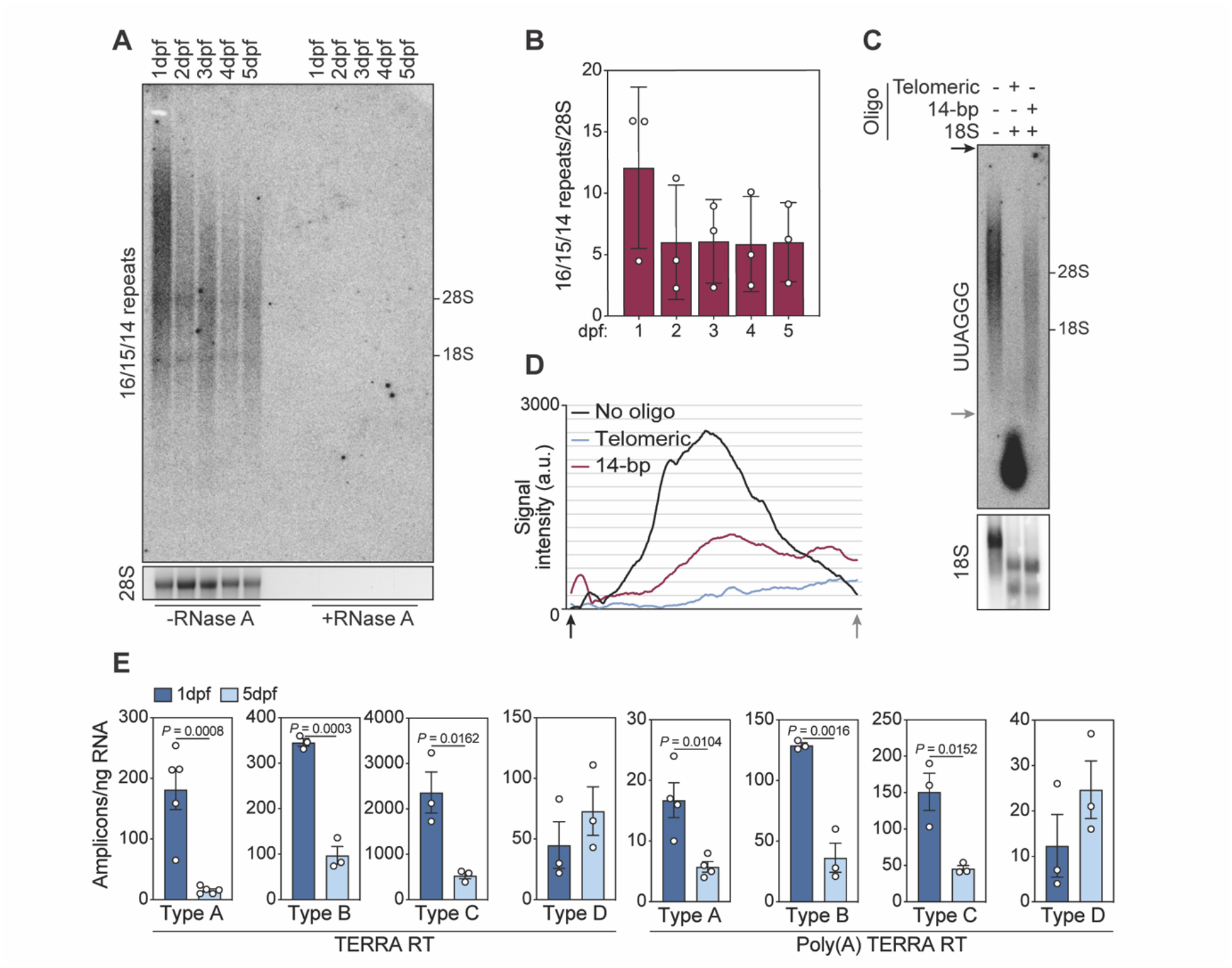
Zebrafish TERRA is transcribed from multiple chromosome ends. (**A**) Northern blot analysis of 16/15/14 repeat-containing transcripts using total RNA from 1–5 dpf embryos. To confirm signal specificity, RNaseA-treated samples were included. The positions of the 28S and 18S rRNAs are indicated. (**B**) Quantification of northern blots as in **A**. Levels of 16/15/14 repeat-containing transcripts were normalized to ethidium bromide-stained 28S rRNA. Bars and error bars are means and SDs from three independent experiments. Each dot represents an independent experiment. At least 50 embryos were collected per time point in each experiment. Statistical significance was determined with one-way ANOVA test. The *p*-value list is provided in Supplemental Table S5. (**C**) Northern blot analysis of total RNA from 5 dpf embryos incubated with RNase H in the presence of oligonucleotides complementary to the 16/15/14 repeats (14-bp) or UUAGGG telomeric repeats (Telomeric). An oligonucleotide complementary to the 18S rRNA was included as control for RNase H digestion efficiency. The positions of the 28S and 18S rRNAs are indicated. (**D**) Signal intensity profiles for northern the blot shown in **C**, representative of three experiments. Arrows in **C** and **D** mark the same lane regions used for signal quantification. (**E**) RT-qPCR quantification of TERRA transcripts from different subtelomeric types. Total RNA form embryos at 1 or 5 dpf was reverse transcribed with a C-rich telomeric primer (TERRA RT) or an oligo(dT) primer (Poly(A) RT), and the cDNA was analyzed with primers specific for each TERRA type. Values were normalized to the number of amplicons detected with known concentration of plasmids containing cloned target sequence. Bars and error bars are means and SEMs from three or five independent experiments. Each dot represents an independent experiment. At least 50 embryos were collected per time point in each experiment. Statistical significance was determined by unpaired t-test. The complete *p*-value list is provided in Supplemental Table S5.

We next developed RT-qPCR assays to quantify TERRA transcripts from different subtelomere types. Total RNA from zebrafish at 1 and 5 dpf was reverse transcribed with a C-rich telomeric primer (TERRA RT; Fig. 3E) and cDNA was analyzed with four primer pairs. The type A primer pair targeted a subset of type A chromosome ends (Supplemental Table S4). The type B, C and D primer pairs targeted repeats shared across chromosome ends. The type B pair also recognized ends with mixed B+C or B+D repeat composition and the type C and D pairs recognized B+C and B+D ends, respectively (Supplemental Table S4). All four primer pairs yielded amplification products whose specificities were confirmed by Sanger sequencing (Fig. 3E and data not shown). The type C primer pair yielded the highest signal, followed by the type B. Because the type B, C and D targets are tandemly repeated, a single TERRA molecule can contain multiple amplifiable targets, complicating direct comparisons of transcript abundance across different types of chromosome ends. Signals were higher at 1 dpf than at 5 dpf in all assays except type D (Fig. 3E), consistent with the stronger northern blot signals at 1 dpf (Fig. 1A). To assess polyadenylation, we also reverse transcribed the RNA with an oligo(dT) primer (Poly(A) TERRA RT; Fig. 3E). All four primer pairs yielded amplification products, with the strongest signal for the type B pair. In all assays except type D, the signal was higher at 1 dpf than at 5 dpf (Fig. 3E).

Together, these results indicate that zebrafish TERRA is transcribed from multiple chromosome ends. The presence of subtelomeric repeat tracts and telomeric UUAGGG repeats within the same transcripts suggests that TERRA promoters lie upstream of the identified subtelomeric repeats and that transcription extends into the telomeric tract. Moreover, while the overall polyadenylated fraction of TERRA varied little during early development, as assessed by northern blotting with the telomeric probe (Fig. 1B), the RT-qPCR results suggest that the developmental patterns of TERRA polyadenylation differ among chromosome-end types.

### TERRA abundance increases in some aging tissues and in second generation *tert*−/− zebrafish

To examine TERRA expression across ages, we performed RT-qPCR on RNA from the eye, brain, gut and ovary of fish at 4, 9 and 24 months of age. These time points correspond to early sexual maturity, mid-adulthood and the onset of aging, respectively (52). Consistent with the northern blot analysis of 18-month-old fish (Fig. 1C), RT-qPCR showed that TERRA abundance varied considerably among organs (Fig. 4A). Mean TERRA levels were generally high in the brain and low in the gut, with the highest levels of type A TERRA found in the ovary. In the brain, mean levels of type B TERRA rose progressively with age. Types A and C also reached their highest mean levels at 24 months, while type D was lowest at that age (Fig. 4A). In the eye, mean levels of types B and C were highest at 24 months, while those of types A and D were lowest (Fig. 4A). In the gut, mean levels of types A and C declined with age, type B showed a variable increase at 24 months, and type D showed little net change between 4 and 24 months (Fig. 4A). In the ovary, mean levels of all four types were lowest at 9 months but rose again by 24 months (Fig. 4A).

**Figure 4.**
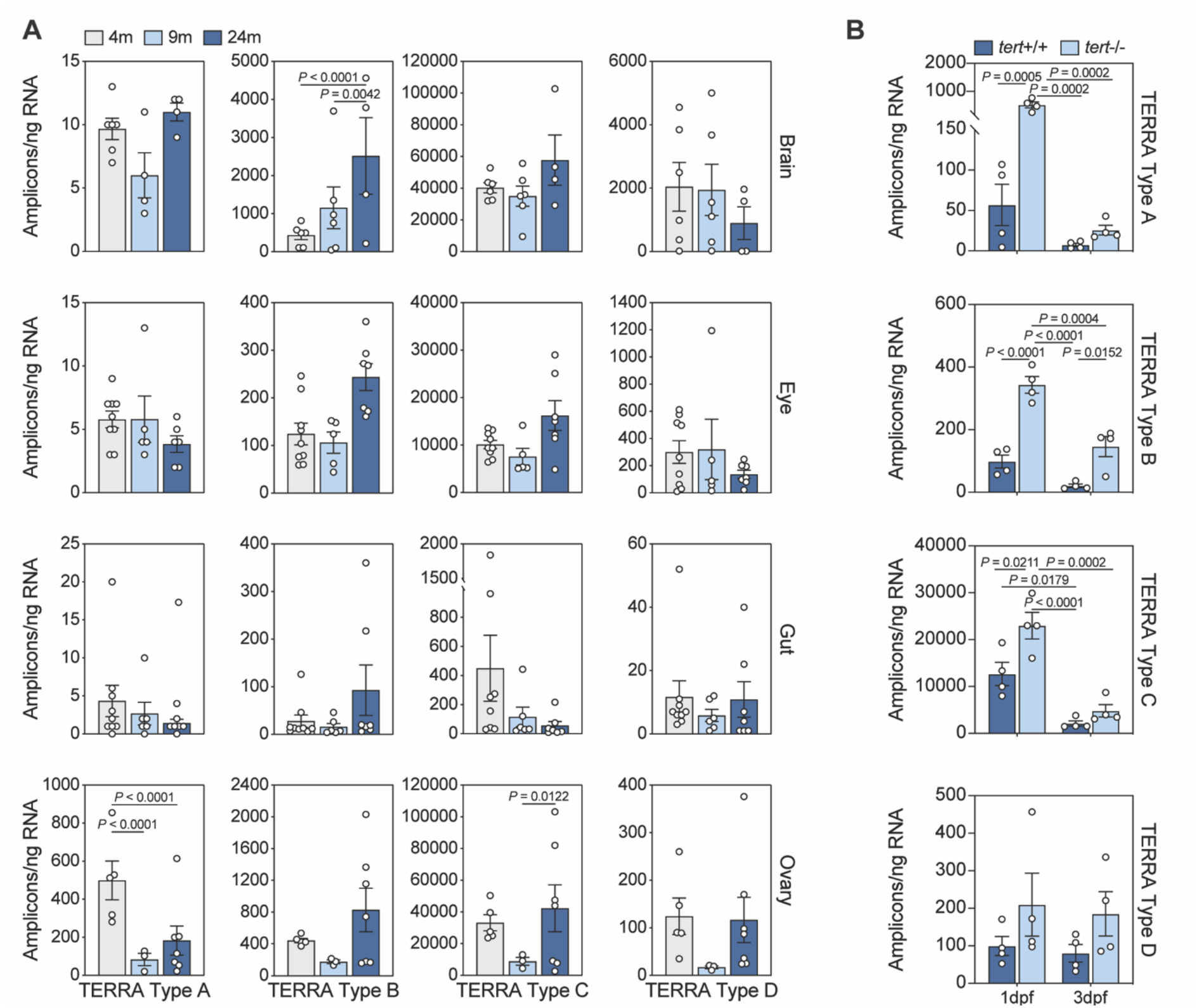
TERRA levels increase with age in a tissue-dependent manner and are elevated in G2 *tert*−/− embryos. (**A**) RT-qPCR quantification of different TERRA transcript types in brain, eye, gut and ovary of 4-, 9-, 24-month-old fish. Total RNA was reverse transcribed with a C-rich telomeric primer and amplicon levels were calculated from standard curves generated with known amounts of plasmid carrying each cloned target sequence. Bars and error are means and SEMs from three to nine independent experiments. Each dot represents an independent experiment. (**B**) RT-qPCR quantification as in **A** in G2 *tert*−/− embryos and wt controls at 1 and 3 dpf. Bars and error are means and SEMs from four independent experiments. Each dot represents an independent experiment. 10 embryos were collected per time point in each experiment. Statistical significance was determined by two-way ANOVA test throughout the figure. The complete *p*-value list is provided in Supplemental Table S5.

We then extracted RNA from pools of second-generation (G2) *tert*−/− mutants and *tert*+/+ controls at 1 and 3 dpf and quantified TERRA by RT-qPCR. Mean levels of all four TERRA types were higher in *tert*−/− mutants than in *tert*+/+ controls at both 1 and 3 dpf. In both genotypes, mean levels of types A–C declined from 1 to 3 dpf, while type D levels changed little (Fig. 4B). Together, these results show that some TERRA types are more abundant in several zebrafish organs at the onset of aging than in young or middle-aged fish, and that TERRA levels are generally elevated early in development in a model of accelerated telomere shortening.

### Developmental defects and a pro-inflammatory response follow induction of TERRA transcription

To probe the physiological relevance of increased TERRA expression *in vivo*, we developed a Tol2-based system to induce TERRA transcription in zebrafish. We fused the VP64 transcriptional activation domain to the TTAGGG-binding domain of fission yeast Teb1p (VPTDB transgene). We also generated a control transgene encoding the Teb1p DNA-binding domain without VP64 (TDB transgene). Both proteins were tagged in frame with GFP and placed under the control of the ubiquitous zebrafish ubiquitin (*ubi*) promoter (Fig. 5A). We injected zebrafish embryos at one-cell stage and confirmed efficient expression of both fusion proteins by GFP fluorescence 24 hours after injection (Fig. 5B,C). Dot blot and northern blot hybridization showed that at 1 and 3 dpf, TERRA levels in VPTDB-injected animals were two- to three-fold higher than in both uninjected and TDB-injected controls (Fig. 5D,E). By 5 dpf, TERRA levels had nearly returned to baseline (Fig. 5D), perhaps reflecting dilution of the injected plasmid or transgene silencing during development. The broad TERRA smear in VPTDB animals resembled that in controls (Fig. 5E), consistent with induction of subtelomere-derived TERRA. This is further supported by the increase in TERRA transcripts containing subtelomeric sequences detected by RT-qPCR in VPTBD-injected larvae (see below).

**Figure 5.**
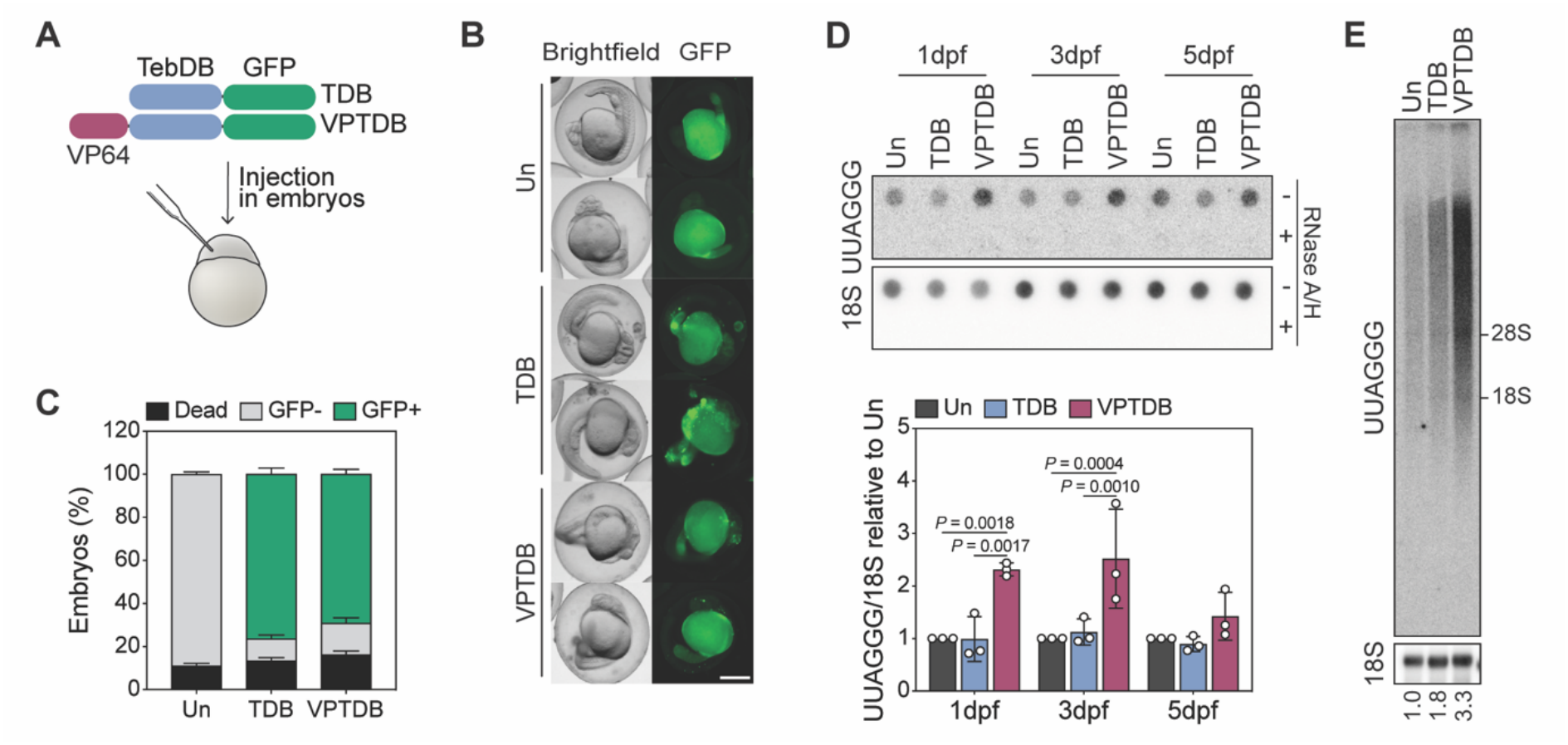
A Tol2-based system induces TERRA transcription in zebrafish embryos. (**A**) Schematic of the TERRA-inducing transgene (VPTDB) and the control transgene (TDB). VPTDB comprises a VP64-TebDB-GFP fusion and TBD a TebDB-GFP fusion. Both transgenes were cloned into Tol2 expression plasmids and injected into zebrafish embryos at the one-cell stage. (**B**) Representative images of injected or uninjected (Un) embryos at 1 dpf. Signal in uninjected embryos is caused by the high yolk autofluorescence. Scalebar: 400 µm. (**C**) Quantification of dead, GFP- and GFP+ embryos at 1 dpf. Bars and error bars are means and SEMs of twenty-two independent experiments. At least 100 embryos were injected per condition in each experiment. (**D**) Dot blot analysis of TERRA UUAGGG repeats using total RNA from 1, 3 and 5 dpf embryos. RNAse A/H-treated samples were included to confirm signal specificity. The same membrane was stripped and re-probed to detect 18S rRNA to control for loading. The graph shows quantification of TERRA levels, normalized to 18S signal and expressed relative to Un embryos. Bars and error bars are means and SDs of three independent experiments. Each dot represents an independent experiment. (**E**) Representative northern blot analysis of TERRA UUAGGG repeats using total RNA from 1 dpf injected embryos. The positions of the 28S and 18S rRNAs are indicated. The same membrane was stripped and re-probed to detect 18S rRNA to control for loading. Numbers below show TERRA signal quantification normalized to 18S signal. Statistical significance for **C** and **D** was determined by two-way ANOVA test. The complete *p*-value list is provided in Supplemental Table S5.

VPTDB- and TDB-injected animals had similar survival rates from 1 to 5 dpf (Fig. 6A). However, VPTDB-injected animals exhibited a range of developmental abnormalities that were evident by 3 dpf. The most common abnormalities were pericardial edema, tail curvature and overall body malformations (Fig. 6B,C). To determine whether these abnormalities were paralleled by increased TERRA abundance, we separated VPTDB-injected larvae at 3 dpf into phenotypically normal (VPTDB-N) and malformed (VPTDB-M, including all types of malformations) groups and quantified GFP and TERRA transcripts by RT-qPCR. VPTDB was injected at the same or a higher concentration than TDB and GFP fluorescence was comparable between the two injection conditions at 1 dpf (Fig. 5C). However, at 3 dpf, GFP transcript levels were similar in VPTDB-M and TDB-injected larvae. Levels were significantly lower in VPTDB-N larvae but remained above those in uninjected controls (Fig. 6D). The lower GFP transcript levels in VPTDB-N larvae could reflect differences in initial construct delivery, transcriptional silencing or transgene mRNA stability. Consistent with their higher transgene expression, VPTDB-M larvae had higher levels of type A–C TERRA than their VPTDB-N siblings. Type A–C TERRA levels were also slightly higher in VPTDB-M larvae than in TDB-injected and uninjected controls, while type D TERRA levels varied little across groups (Fig. 6E).

**Figure 6.**
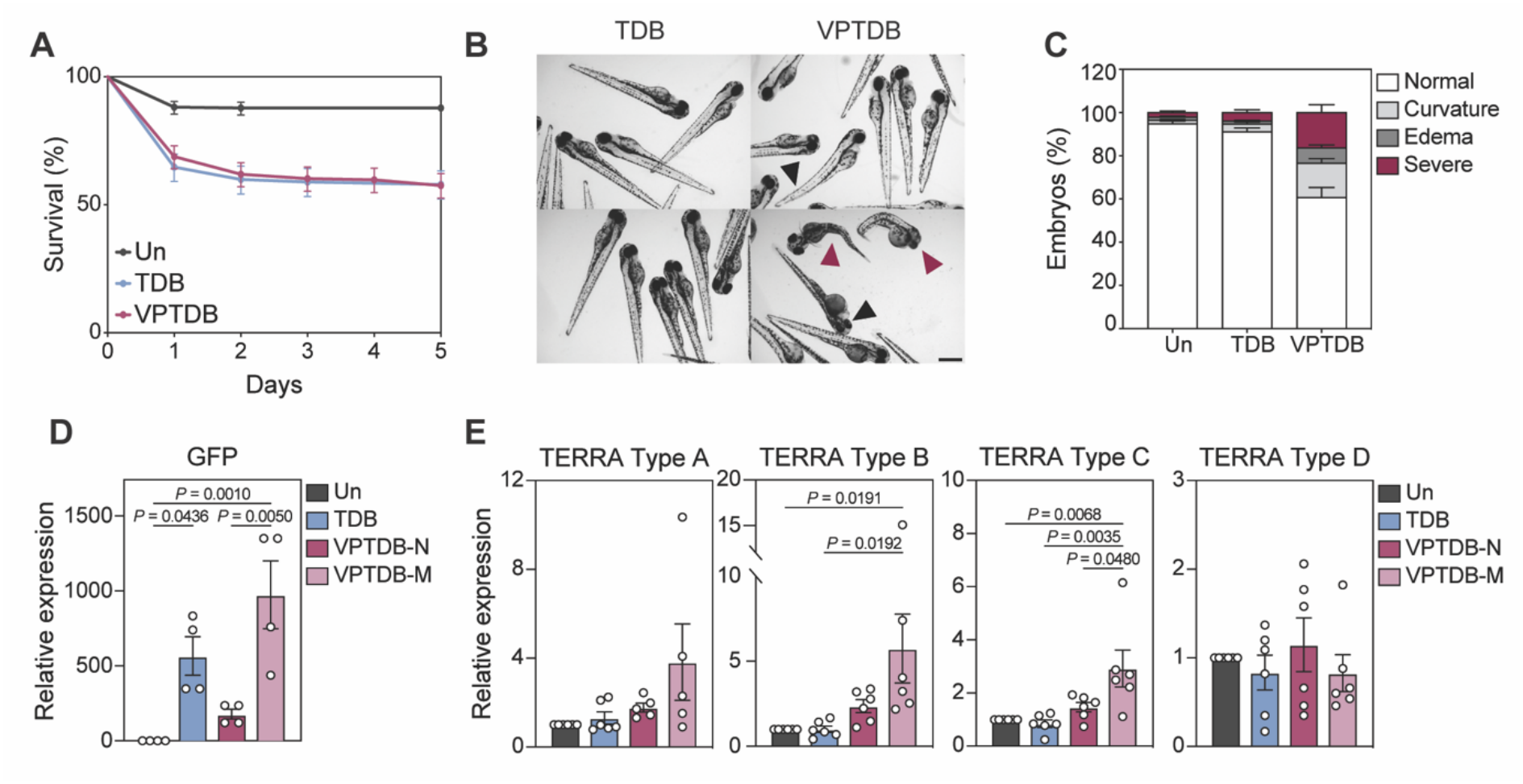
Embryos with increased TERRA transcription display developmental malformations. (**A**) Kaplan-Meier survival curves of uninjected, TDB- and VPTDB-injected embryos at 1–5 dpf from six independent experiments. At least 100 embryos were injected per condition in each experiment. Error bars indicate 95% confidence interval. (**B**) Representative images of the developmental malformations observed at 3 dpf. Black arrowheads point to embryos with pericardial edema and tail curvature, red arrowheads to embryos with severe deformities. Scalebar: 300 µm. (**C**) Quantification of developmental malformations at 3 dpf. Bars and error bars are means and SEMs of twenty-two independent experiments. Each dot represents an independent experiment At least 100 embryos were injected per condition in each experiment. (**D**) RT-qPCR analysis of GFP expression in injected embryos at 3 dpf. VPTDB injected embryos were divided in phenotypically normal (VPTDB-N) and malformed (VPTDB-M). Values were normalized to the eef1α and expressed relative to Un embryos. Bars and error bars are means and SEMs of four independent experiments. Each dot represents an independent experiment. **(E)** RT-qPCR analysis of TERRA classes in injected embryos at 3 dpf. Values were normalized to the eef1α and expressed relative to Un embryos. Bars and error bars are means and SEMs of six independent experiments. Each dot represents an independent experiment. Statistical significance for **C**, **D** and **E** was determined by two-way ANOVA test. The complete *p*-value list is provided in Supplemental Table S5.

We then performed RNA sequencing of VPTDB-N and VPTDB-M larvae and TDB and uninjected controls at 3 dpf. Gene expression changes were detectable in all VPTDB larvae and were most pronounced in VPTDB-M ones (Supplemental Fig. 2A). Relative to TDB controls, genes downregulated in VPTDB-M larvae were enriched for gene ontology terms related to carbohydrate metabolism and organic acid transport (Supplemental Fig. 2B), while upregulated genes were enriched for terms related to immune and defense responses (Fig. 7A). VPTDB-M larvae showed markedly higher expression of interferon-stimulated genes, inflammatory cytokines and NF-κB-responsive genes, indicating activation of interferon and NF-κB signaling (Fig. 7A,B). RT-qPCR quantification of transcripts encoding selected inflammatory cytokines (*tnfa*, *il1b* and *il6*) and interferon pathway genes (*ifnphi1*, *isg15*, *mxa* and *stat1b*) corroborated the pro-inflammatory transcriptional signature observed by RNA-seq (Fig. 7C). Because transposable element (TE) transcripts can trigger inflammatory signaling in zebrafish embryos (49), we examined TE expression in the RNA-seq data. Only four TE annotations were significantly differentially expressed between VPTDB-M and TDB-injected larvae. Three LTR retrotransposon annotations were downregulated and only *Penelope-2_DR* was upregulated (Supplemental Fig. 2C). This limited increase in TE expression argues against widespread TE derepression as a major driver of the inflammatory response in VPTDB-M larvae.

**Figure 7.**
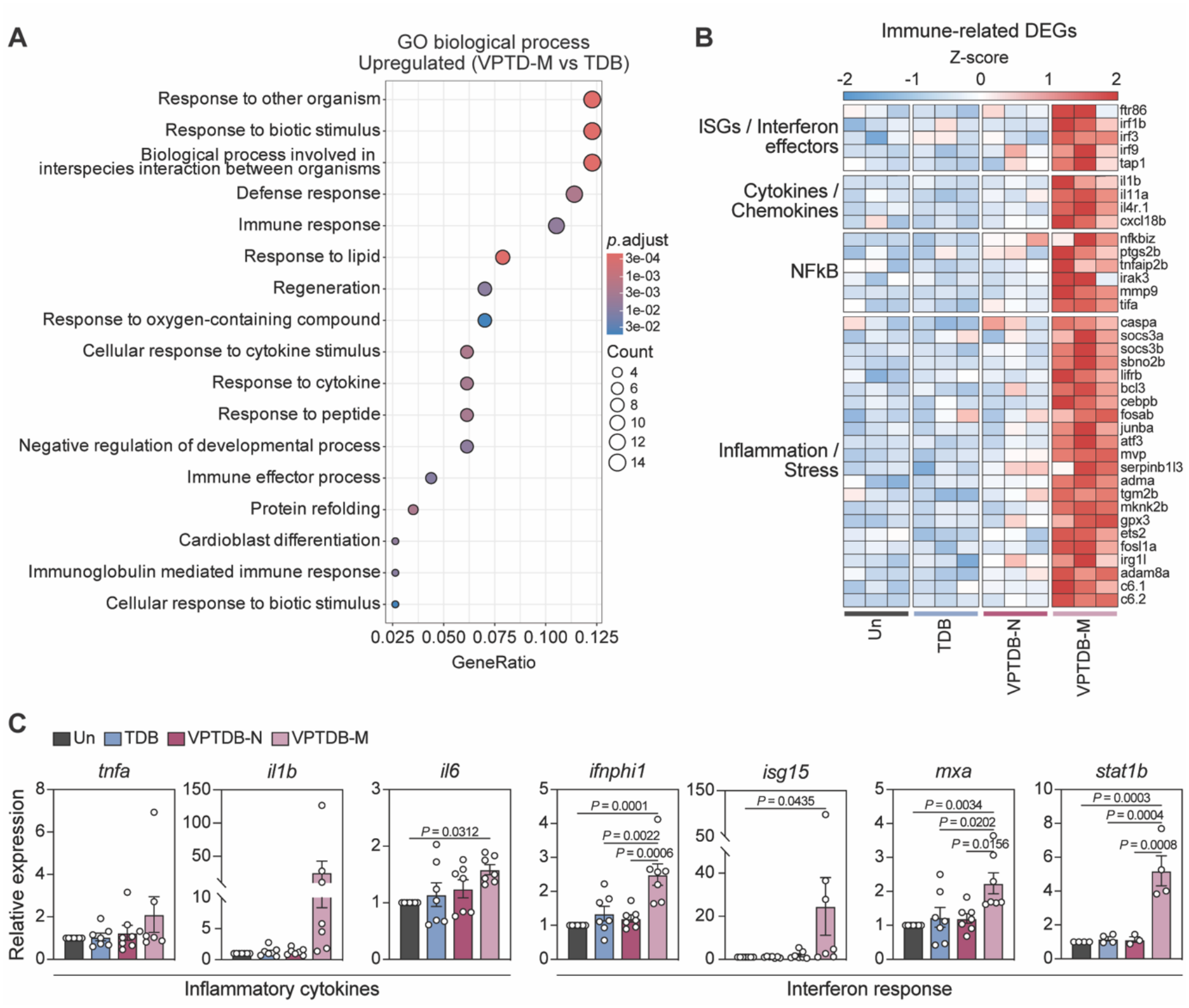
Induced TERRA transcription triggers a pro-inflammatory response. (**A**) GO terms upregulated in VPTDB-M relative to the TDB group, identified by GSEA. Gene sets related to inflammation and cellular stress pathways were enriched in VPTDB-M. (**B**) Immune-related genes significantly upregulated in VPTDB-M relative to TDB. Only genes whose Gene Ontology (GO) biological process terms related to inflammation and immunity, with a fold change of >2 and a false-discovery rate (FDR)-adjusted *p*-value ≤0.05, are shown. Panels **A** and **B** are based on RNA-seq data obtained from 3 dpf larvae in three independent experiments. (**C**) RT-qPCR analysis of markers of inflammation (*tnfa*, *il1b*, *il6*) and of interferon response (*ifnphi1*, *isg15*, *mxa*, *stat1b*) in injected embryos at 3 dpf. Values were normalized to the *eef1α* and expressed relative to Un embryos. Bars and error bars are means and SEMs of at least four independent experiments. Each dot represents an independent experiment. Statistical significance was determined by one-way ANOVA test. The complete *p*-value list is provided in Supplemental Table S5.

Given that telomere shortening and dysfunction can trigger inflammation in zebrafish (43,45), we asked whether induction of TERRA transcription was accompanied by changes in telomere length or DNA damage signaling. We measured telomere length at 1 and 3 dpf in VPTDB, TDB, and uninjected animals by telomere restriction fragment (TRF) analysis and Oxford Nanopore long-read sequencing. As an additional injection control, we included animals injected with a Tol2-based plasmid carrying a *ubi*-GFP cassette. Neither assay detected significant differences in telomere length among the groups (Supplemental Fig. 3A,B). We also assessed the DNA damage marker γH2AX at 3 dpf by immunofluorescence and western blotting and found no increase in VPTDB-injected larvae relative to controls (Supplemental Fig. 3C–E). Together, these data indicate that TERRA induction did not detectably alter telomere length or integrity under our experimental conditions.

### MDA5 inhibition attenuates inflammation and developmental defects following TERRA transcription induction

To identify the pathways that mediate the inflammatory response associated with increased TERRA transcription, we used morpholinos targeting the mRNAs of MDA5 and RIG-I and a loss-of-function *sting*−/− mutant (45).

We first co-injected the VPTDB construct with either an *mda5*-targeting or a control (Ctrl) morpholino. Injection efficiency was comparable between groups (Fig. 8A). At 3 dpf, the *mda5* morpholino reduced both the frequency and severity of developmental malformations (Fig. 8B). RT-qPCR at 3 dpf confirmed that TERRA was increased in VPTDB co-injected with either morpholinos, although the difference in TERRA levels between VPTDB-N and VPTDB-M groups was less pronounced in the *mda5* morphants compared to Ctrl animals (Fig. 8C). This was most likely caused by the fact that embryos with high TERRA levels that would have previously been classified as VPTDB-M no longer developed malformations upon *mda5* knockdown, despite keeping increased TERRA. In both VPTDB groups, the *mda5* morpholino reduced *il1b* and *isg15* mRNA abundance to levels comparable to those in control larvae (Fig. 8D).

**Figure 8.**
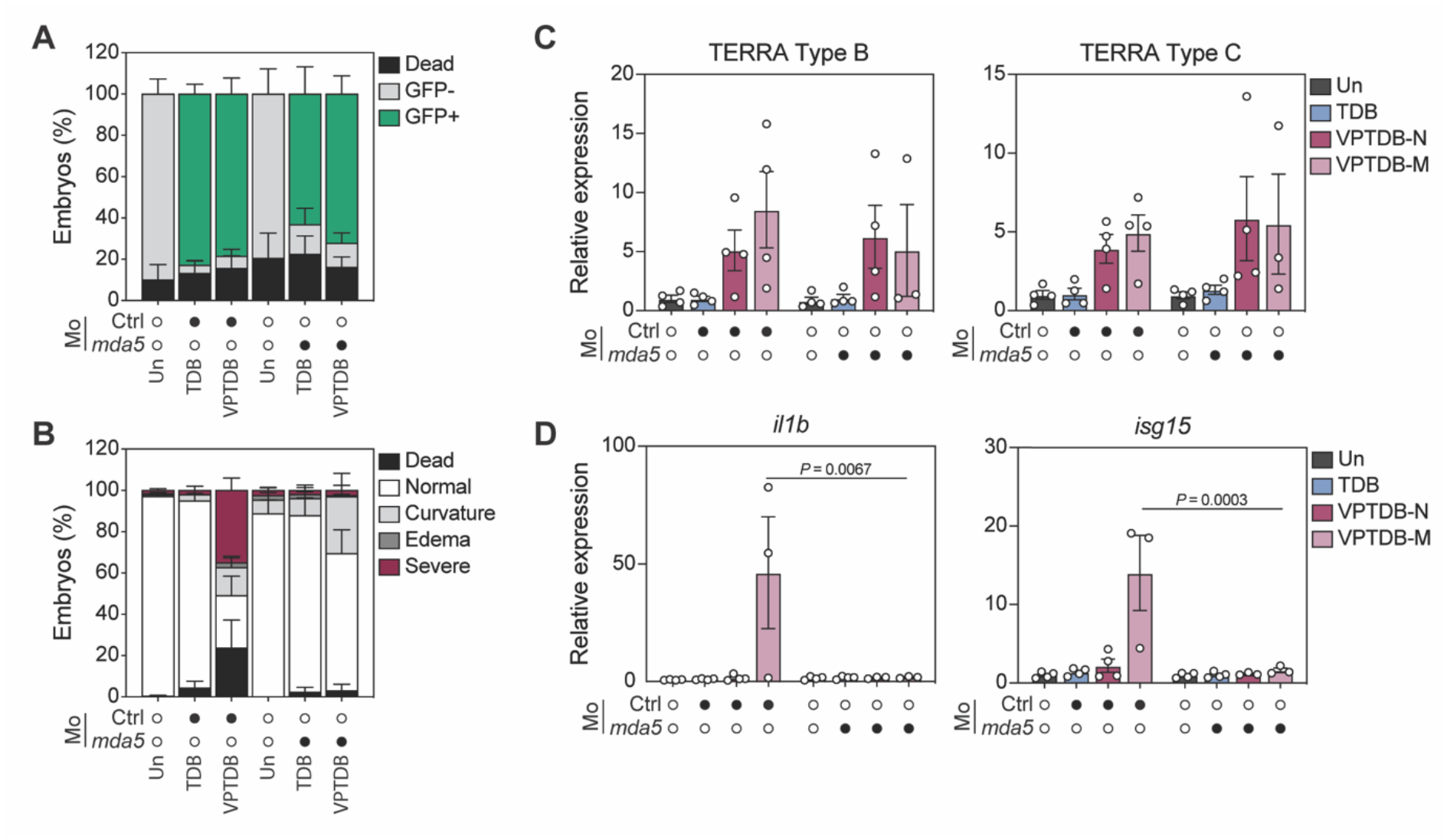
TERRA-induced malformations and inflammatory response are ameliorated in *mda5* morphants. (**A**) Quantification of dead, GFP- and GFP+ embryos injected with *mda5* or control (Ctrl) morpholinos at 1 dpf. Bars and error bars are means and SEMs of four independent experiments. At least 13 embryos were injected per condition in each experiment. (**B**) Quantification of developmental malformations of injected embryos at 3 dpf. Bars and error bars are means and SEMs of four independent experiments. At least 13 embryos were injected per condition in each experiment. (**C**) RT-qPCR analysis of TERRA classes at 3 dpf. Values were normalized to the *eef1α* and expressed relative to Un embryos. Bars and error bars are means and SEMs of four independent experiments Each dot represents an independent experiment. (**D**) RT-qPCR analysis of *il1b* and *isg15* at 3 dpf. Values were normalized to the *eef1α* and expressed relative to Un embryos. Bars and error bars are means and SEMs of four independent experiments. Each dot represents an independent experiment. Statistical significance was determined by two-way ANOVA test throughout the figure and only selected *p*-values are shown. The complete *p*-value list is provided in Supplemental Table S5.

We next co-injected the VPTDB construct with a morpholino targeting *rig-i*. Injection efficiency was comparable across groups (Supplemental Fig. 4A). The *rig-i* morpholino increased the frequency of severe developmental malformations in both TDB- and VPTDB-injected larvae, substantially reducing the size of the VPTDB-N group (Supplemental Fig. 4B). TERRA levels were similarly elevated in VPTDB larvae co-injected with either the *rig-i* or the control morpholino (Supplemental Fig. 4C). The *rig-i* morpholino increased *il1b* and *isg15* mRNA levels in VPTDB-M larvae relative to their control morpholino counterparts (Supplemental Fig. 4D). Finally, we injected the VPTDB construct in second-generation *sting*−/− embryos and their wt counterparts (*sting*+/+). VPTDB-injected *sting*−/− embryos displayed elevated TERRA levels (Supplemental Fig. 4G), developed severe malformations (Supplemental Fig. 4F) and showed increased expression of *il1b* and *isg15* mRNAs (Supplemental Fig. 4H), with no difference from *sting*+/+ embryos.

Together, these findings show that the RNA sensor MDA5 mediates the inflammatory response to elevated TERRA and suggest that this response contributes to the developmental malformations. Consistent with this interpretation, systemic induction of *il1b* in zebrafish larvae caused pericardial edema and fin-fold degradation (53). RIG-I appears to be dispensable for the inflammatory response. However, the increased frequency of malformations in TDB-injected controls suggests a role for *rig-i* in normal larval development and complicates interpretation of the VPTDB-M phenotype. STING is dispensable for both the inflammatory response and severe developmental malformations following induction of TERRA transcription. This is compatible with the role of STING in inflammation and premature ageing in telomerase-deficient zebrafish, where cytosolic DNA is thought to trigger cGAS–STING signaling (45).

## DISCUSSION

Our work establishes zebrafish as an excellent model for studying TERRA regulation and function in an intact vertebrate. Zebrafish TERRA shares several features with TERRA in humans, mice and yeasts, including a broad transcript size distribution, partial polyadenylation and punctate nuclear localization (3–5,7,15,17,18). The size distribution may reflect the heterogeneous length of the transcribed telomeric tracts (27,54). Variation in subtelomeric start sites across chromosome ends and in termination sites within the telomeric repeat tract could also contribute to this heterogeneity (15,21). Approximately 40– 50% of zebrafish TERRA is polyadenylated during early development, compared with an estimated 10% in HeLa cells (15,17). While this might suggest that the proportion of polyadenylated TERRA declines as zebrafish mature, the low poly(A)+ TERRA reported in HeLa cells could be specific to this cell line or a general feature of telomerase-positive cancer cells. Measuring TERRA polyadenylation in normal human tissues should clarify this point.

Zebrafish subtelomeres contain several repeat families shared among chromosome ends, as it is the case in other eukaryotes (55,56). The 16/15/14 repeats are the most widespread and were found within a subset of TERRA transcripts. Mapping TERRA transcription start sites relative to the 16/15/14 repeats and their flanking sequences should help determine where transcription initiates. The detection of 16/15/14 repeats and other subtelomeric repeat families in TERRA transcripts indicates that multiple classes of chromosome ends contribute to the TERRA pool, as in other organisms (10,57). TERRA types A–C showed similar patterns of variation in abundance across the conditions examined, while type D TERRA abundance varied comparatively little. These patterns suggest that TERRA regulation may differ among transcript types, potentially at the level of polyadenylation. Such differences would parallel the transcript-specific regulation described for human and yeast TERRA (57,58).

During early zebrafish development, TERRA abundance was highest at 1 dpf and was approximately half that level from 2 to 5 dpf. The early peak could reflect the persistence of maternally deposited transcripts, higher transcription rates before telomeric heterochromatin is fully established, or a combination of the two. TERRA abundance also varied substantially among adult zebrafish organs, as previously observed in mice and humans (7,12,17). These differences could reflect tissue-specific transcription rates or differences in polyadenylation, given its link to TERRA stability in human cells (15). The strong TERRA signal in the larval brain and its high abundance in the adult brain suggest that brain enrichment is established early and persists into adulthood. The high TERRA abundance in the eye may partly reflect expression in retinal neurons.

The age-associated changes in TERRA abundance were also organ dependent. Several TERRA types were more abundant in the brain and eye of older zebrafish, paralleling the age-associated increase in TERRA reported in the human brain (12). Because telomeres shorten with age in the zebrafish brain (59), the increase in TERRA abundance may partly reflect a transcriptional response to shortening, as described in other systems (16,22–24). The elevated TERRA levels in second-generation *tert*−/− embryos, which have extremely short telomeres, are consistent with this interpretation. In the gut, however, the TERRA types we examined remained comparatively low and stable despite age-associated telomere shortening and DNA damage (40). Although TERRA types other than those we analyzed may increase in the aging gut, it is likely that the transcriptional response to telomere shortening may vary among organs. In addition, in the brain, telomeric DNA damage may also contribute to TERRA induction, either independently of shortening or alongside it. Markers of oxidative damage accumulate in the aging zebrafish brain (60,61) and oxidative stress induces TERRA transcription in mammalian cells (62,63). Oxidative damage could therefore contribute to TERRA accumulation in the aging brain, where elevated TERRA may in turn limit further oxidative damage at chromosome ends, as proposed in human cells (64,65).

Building on our finding that MDA5 mediates the inflammatory response to elevated TERRA in zebrafish larvae and on our previous work in telomerase-deficient zebrafish (45), we propose two models by which TERRA promotes age-associated inflammation. In the first model, age-related stresses such as oxidative damage increase TERRA abundance, triggering MDA5-dependent inflammation independently of telomere shortening. In the second model, progressive telomere shortening engages two partially overlapping innate immune responses. Increased TERRA transcription elicits MDA5-dependent inflammation before telomeres become critically short and lose end protection. With further shortening, chromosome instability generates cytosolic DNA that activates cGAS-STING signaling. In both models, TERRA acts as a “communicator” that links local telomere damage to a potentially systemic inflammatory response, as defined by the initiator–communicator–effector framework for communication between organs during aging (66).

Several questions remain open, including how TERRA engages MDA5. MDA5 recognizes dsRNA in the cytoplasm and assembles into filaments along RNA duplexes to initiate innate immune signaling (67). TERRA could directly activate MDA5 by pairing with as-yet-unidentified complementary RNAs or by adopting structures that mimic features of canonical MDA5 substrates. Alternatively, elevated TERRA could promote the accumulation of other endogenous dsRNAs that activate MDA5. Another question is whether TERRA-dependent RNA sensing precedes STING activation in the same tissues as telomeres shorten and to what extent the two responses overlap. Telomerase-deficient zebrafish are well suited to test whether inhibiting TERRA or MDA5, either alone or in combination with STING, can alleviate premature tissue degeneration and whether the contribution of each pathway changes as telomeres erode. Such studies will help establish the clinical relevance of the TERRA–MDA5 axis and could identify therapeutic targets for limiting inflammation and slowing tissue decline during aging and in diseases associated with short or dysfunctional telomeres.

## DATA AVAILABILITY

The raw and processed RNA-seq data of Fig. 7 and Supplemental Fig. 2 have been deposited in NCBI Gene Expression Omnibus (GEO) under accession number GSE361532. Telo-seq data of Fig. S3 been deposited in the NCBI Sequence Read Archive (SRA) under accession number PRJNA1581716.

## ACKNOWLEDGEMENTS

We thank Leonor Saúde (GIMM) and Leonard Zon (Boston Children’s Hospital and Harvard Medical School, Boston, USA) for reagents, Leonor Saúde and Eirini Trompouki (IRCAN) for their advice on zebrafish experiments, Joana Rodrigues for assistance with the RNA-seq and Telo-seq analysis, Giulia Allavena and Madalena Pimentel Marques for raising the telomerase- and *sting*-deficient zebrafish. We also thank the Aquatic, Genomics, Bioimaging and Histopathology Platforms of GIMM and the PEMAV Platform of IRCAN for technical support, and the members of the Azzalin and Godinho Ferreira laboratories for helpful discussions.

## AUTHOR CONTRIBUTIONS

M.A. and C.M.A. conceptualized the study and wrote the manuscript. M.A. performed all experiments and analyzed the data. M.G.F. helped design the experiments involving *tert* and *sting* mutant lines, provided both lines and contributed to writing the manuscript. C.M.A. and M.G.F. provided funding.

## SUPPLEMENTAL FIGURES

**Supplemental Figure S1.**
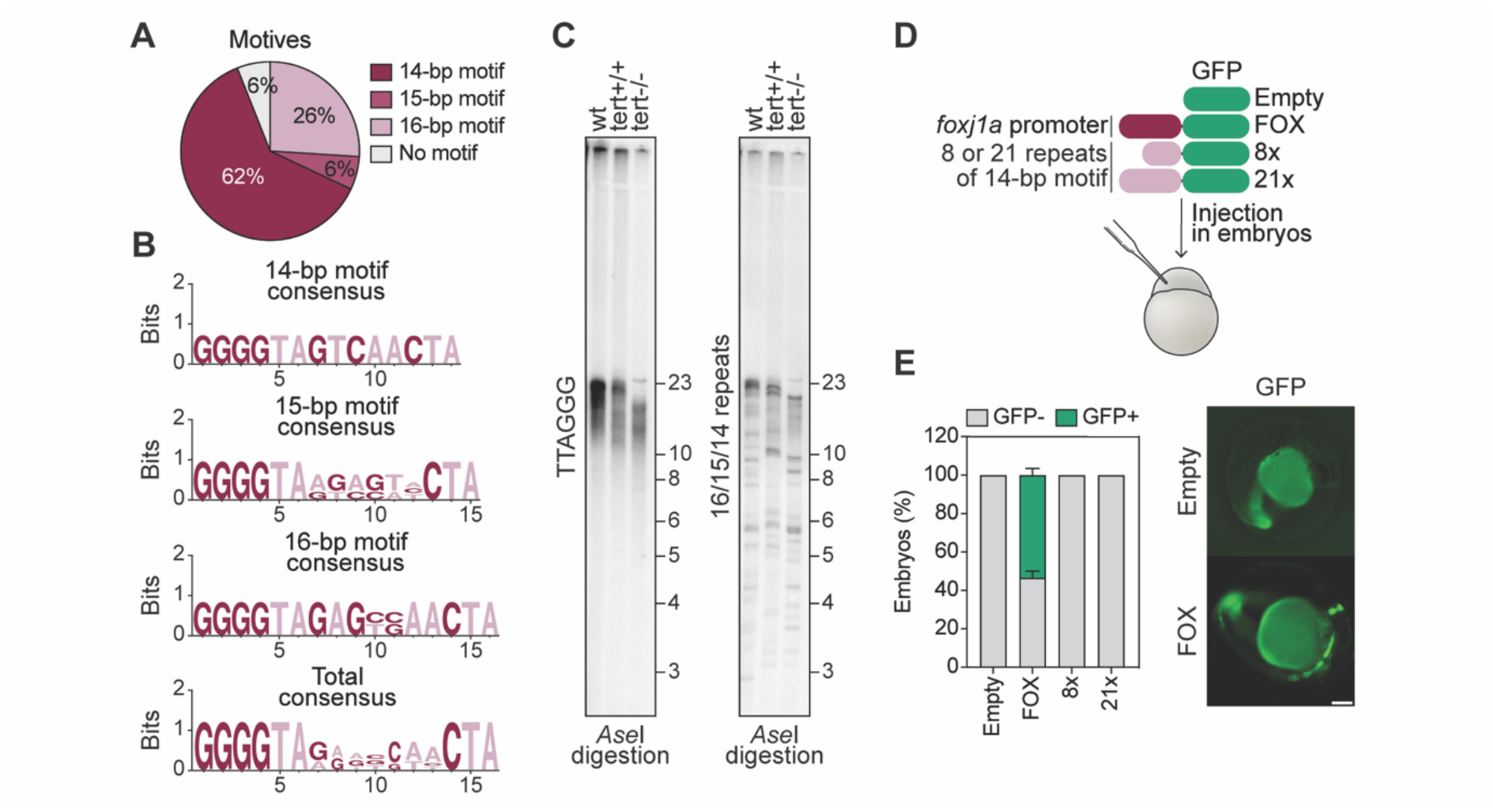
The 16/15/14 repeats are part of zebrafish subtelomeres and lack promoter activity. (**A**) Distribution of the 16-, 15- and 14-bp motifs across the 50 zebrafish subtelomeres. (**B**) Consensus sequences of the individual motifs and the full 16/15/14 repeat. (**C**) Telomere length analysis by Southern blot following *Ase*I digestion of genomic DNA extracted from fins of 8-months-old fish. The membrane was hybridized with a radioactive probe identical to the 14-bp motif and recognizing all three variants. The same membrane was stripped and re-probed with a telomeric probe. Molecular weight markers are indicated on the right in kb. (**D**) Schematic of the Tol2 constructs used in reporter promoter assays. Upstream of the GFP reporter, the constructs carry 8 or 21 copies of the 14-bp motif (8× and 21×), the zebrafish *foxj1a* promoter (FOX, positive control), or no insert (Empty, negative control). Constructs were injected in one-cell stage embryos. (**E**) Quantification of GFP- and GFP+ embryos at 1 dpf injected with promoter reporter constructs. Representative images are shown on the right. Scalebar: 200 µm. Bars and error are means and SDs from three independent experiments for Empty and FOX, two independent experiments for 8x and one experiment for 21x. At least 100 embryos were injected per condition in each experiment. Statistical significance was determined by one-way ANOVA test. The *p*-value list is provided in Supplemental Table S5.

**Supplemental Figure S2.**
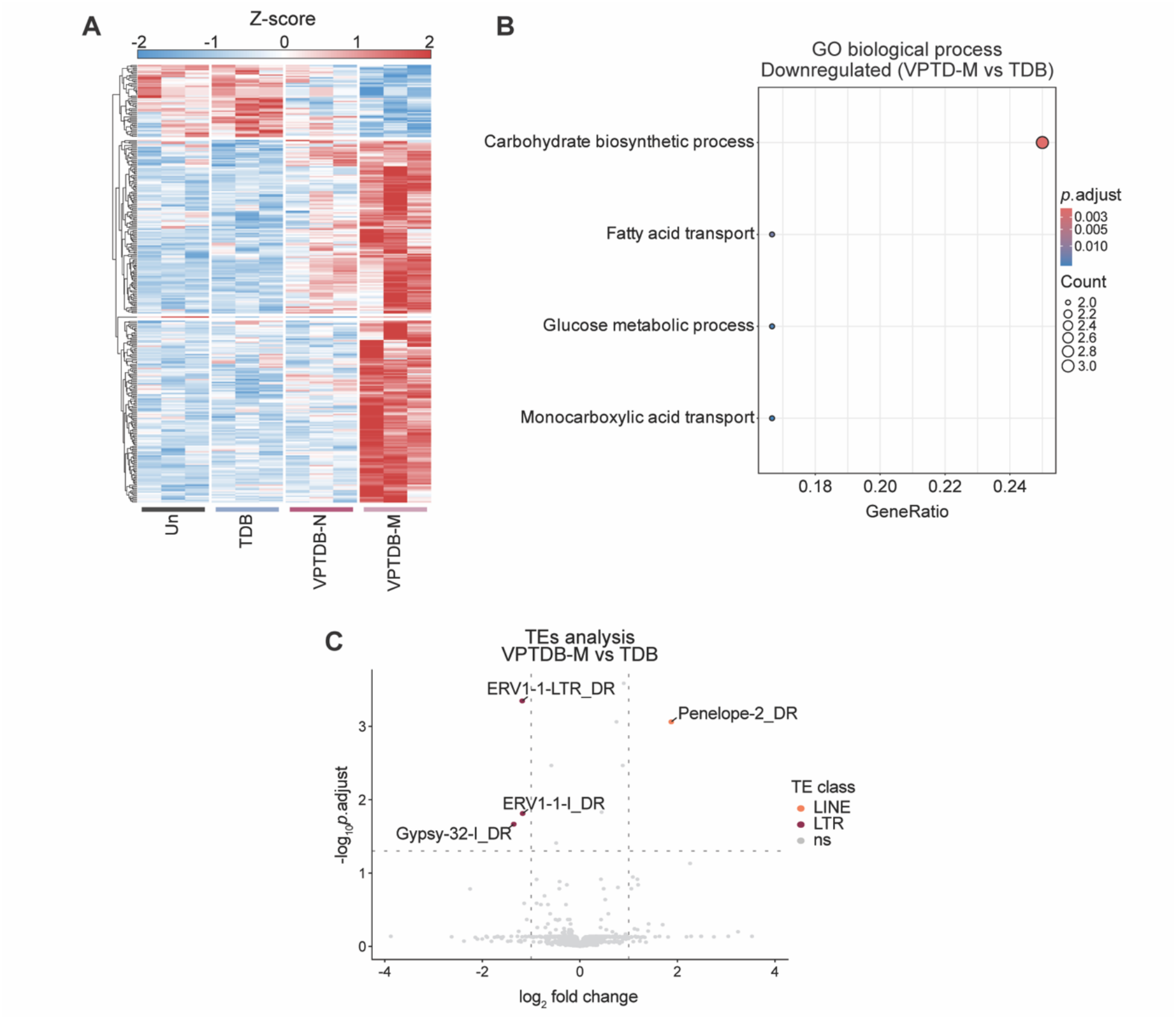
Embryos with induced TERRA transcription show an inflammatory transcriptional profile without widespread activation of transposable elements. **(A)** Heat map representing differentially expressed genes (DEGs) in VPTDB-M relative to TDB and uninjected (Un) groups. DEGs with a fold change of >2 and an adjusted *p*-value ≤0.05 are shown. (B) GO terms downregulated in VPTDB-M relative to the TDB group, identified by GSEA. (C) Volcano plot of transposable element (TE) subfamilies differentially expressed in VPTDB-M relative to the TDB group. Subfamilies with a fold change of >2 and an adjusted *p*-value ≤0.05 are colored by TE class. All panels are based on RNA-seq data obtained from 3 dpf larvae in three independent experiments.

**Supplemental Figure S3.**
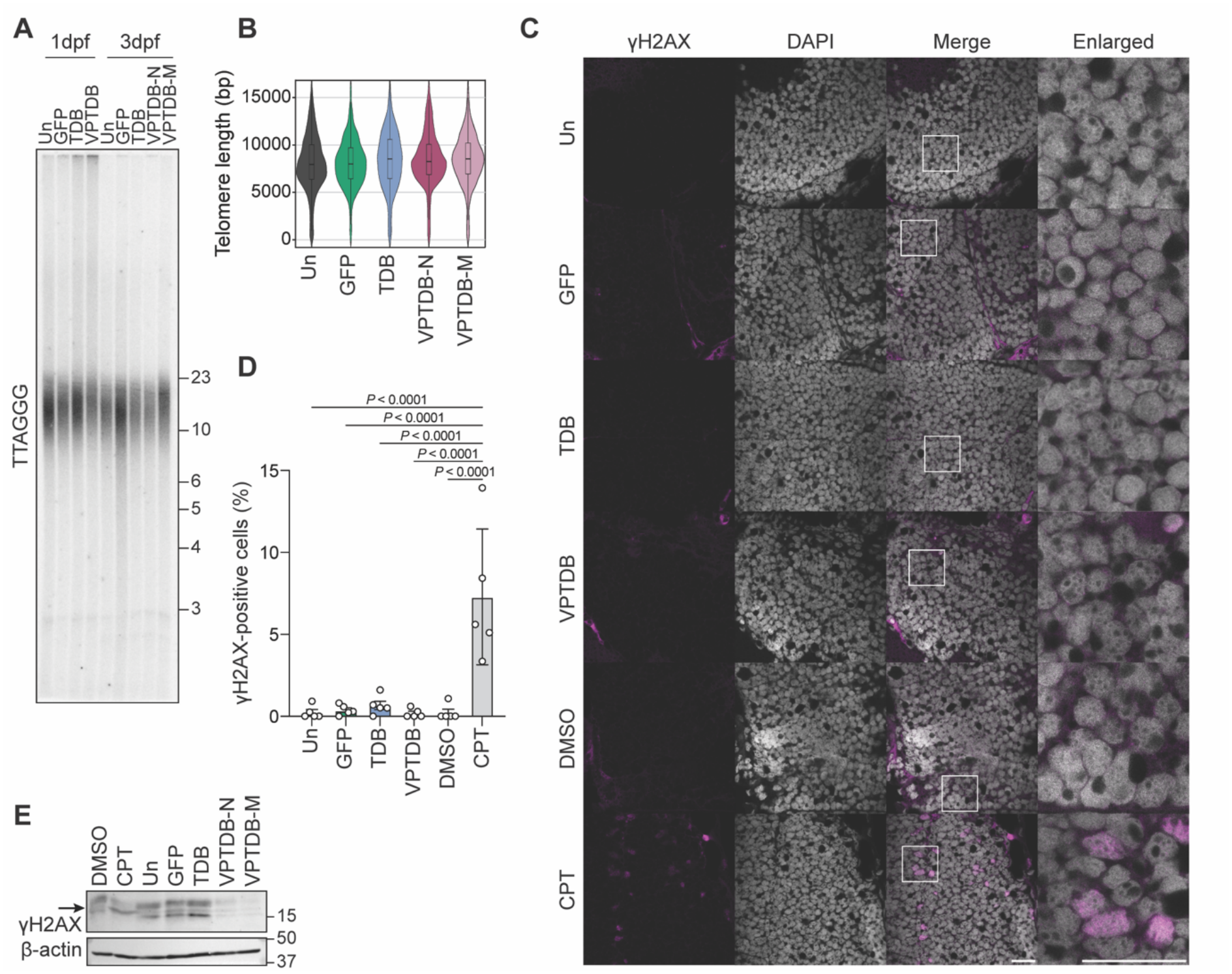
Embryos with induced TERRA transcription do not show signs of telomere dysfunction. (**A**) TRF analysis of total genomic DNA from injected embryos at 1 and 3 dpf. A GFP-only control was included to exclude confounding effects of injection stress. Molecular weight markers are indicated in kb on the right. (**B**) Violin plots of telomere length in injected embryos at 3 dpf assessed by Oxford Nanopore long-read sequencing. Each violin represents the distribution of telomeres lengths from reads pooled from across two independent experiments. The total number of reads analyzed per condition were 2632 for Un, 4805 for GFP, 2244 for TDB, 2000 for VPTDB-N, and 2200 for VPTDB-M. Molecular weights are indicated in bp. (**C**) Representative images of γH2AX indirect immunofluorescence (IF) performed on injected embryos at 3 dpf. Camptothecin (CPT) treatment was included as positive control for signal detection. Scalebar: 20 µm. (**D**) Quantification of γH2AX IF as in **C**. Bars and error bars are means and SEMs of five larvae from two independent experiments. Each dot represents one experiment. Statistical significance was determined by one-way ANOVA test. The complete *p*-value list is provided in Supplemental Table S5. (**E**) Western blot analysis of γH2AX levels in injected embryo at 3 dpf. β-actin serves as loading control. Molecular weight markers are indicated in kDa on the right. The arrow points to the position of the bands corresponding to γH2AX (17 kDa).

**Supplemental Figure S4.**
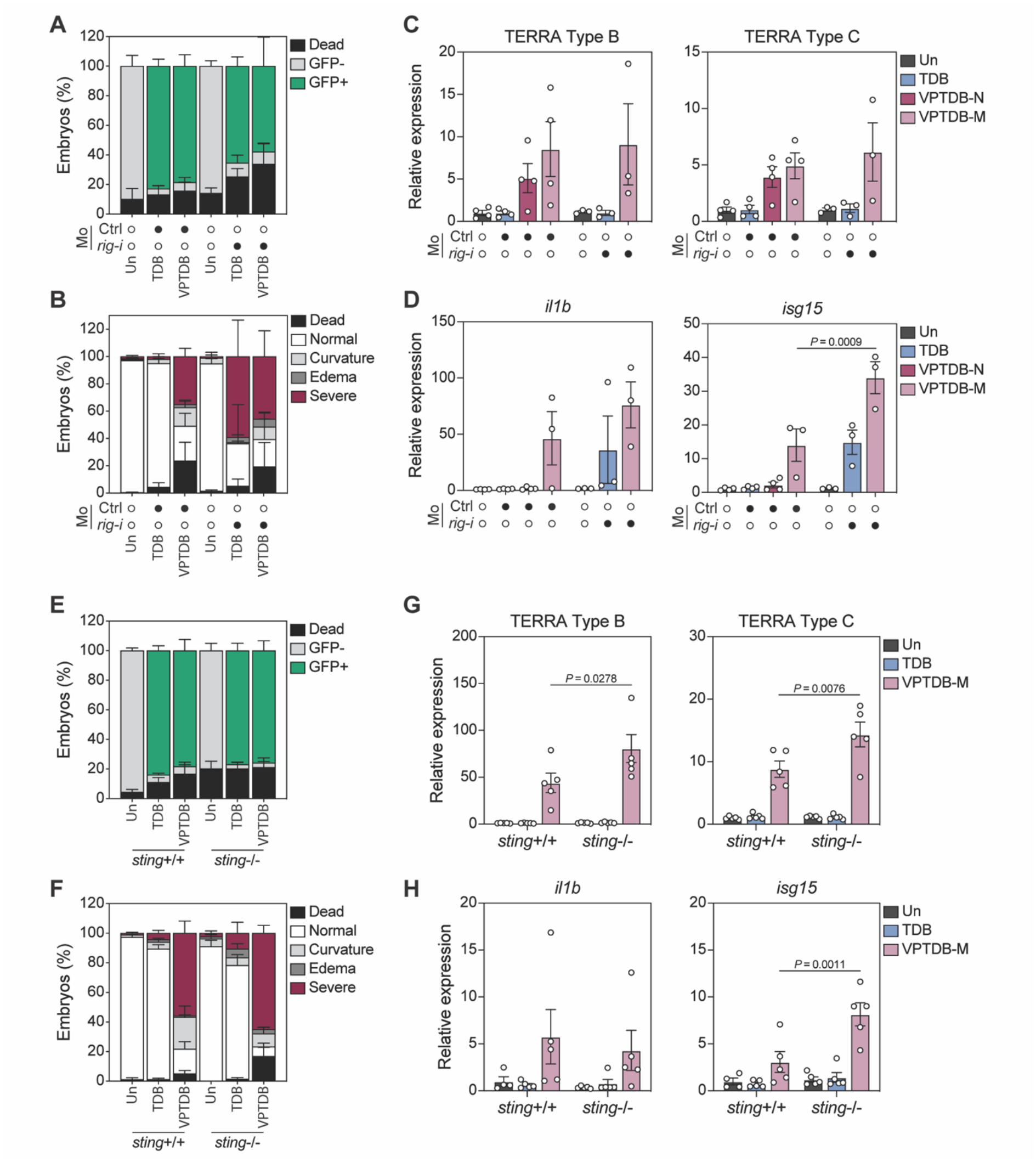
Developmental malformations and inflammation persist upon TERRA induction in *rig-i* morphants and *sting* mutants. **(A)** Quantification of dead, GFP- and GFP+ embryos injected with Ctrl or *rig-i* morpholinos at 1 dpf. Bars and error bars are means and SEMs of at least three independent experiments. Each dot represents one experiment. At least 13 embryos were injected per condition in each experiment. **(B)** Quantification of developmental malformations of embryos injected with Ctrl or *rig-i* morpholinos at 3 dpf. Bars and error bars are means and SEMs of at least three independent experiments. At least 13 embryos were injected per condition in each experiment. **(C)** RT-qPCR analysis of TERRA classes at 3 dpf. Values were normalized to the *eef1α* and expressed relative to Un embryos. Bars and error bars are means and SEMs of at three or four independent experiments. Each dot represents one experiment. **(D)** RT-qPCR analysis of *il1b* and *isg15* at 3 dpf. Values were normalized to the *eef1α* and expressed relative to Un levels. Bars and error bars are means and SEMs of three independent experiments. Each dot represents one experiment. **(E)** Quantification of dead, GFP- and GFP+ *sting*+/+ and *sting*−/− injected embryos at 1 dpf. Bars and error bars are means and SEMs of five independent experiments. At least 22 embryos were injected per condition in each experiment. **(F)** Quantification of developmental malformations of *sting*+/+ and *sting*−/− injected embryos at 3 dpf. Bars and error bars are means and SEMs of five independent experiments. Each dot represents one experiment. At least 22 embryos were injected per condition in each experiment. **(G)** RT-qPCR analysis of TERRA classes at 3 dpf. Values were normalized to the *eef1α* and expressed relative to Un embryos. Bars and error bars are means and SEMs of five independent experiments. Each dot represents one experiment. **(H)** RT-qPCR analysis of il1b and isg15 at 3 dpf. Values were normalized to the *eef1α* and expressed relative to Un embryos. Bars and error bars are means and SEMs of five independent experiments. Statistical significance was determined by two-way ANOVA test throughout the figure and only selected *p*-values are shown. The complete *p*-value list is provided in Supplemental Table S5.

## SUPPLEMENTAL TABLES

**Supplemental Table S1.**
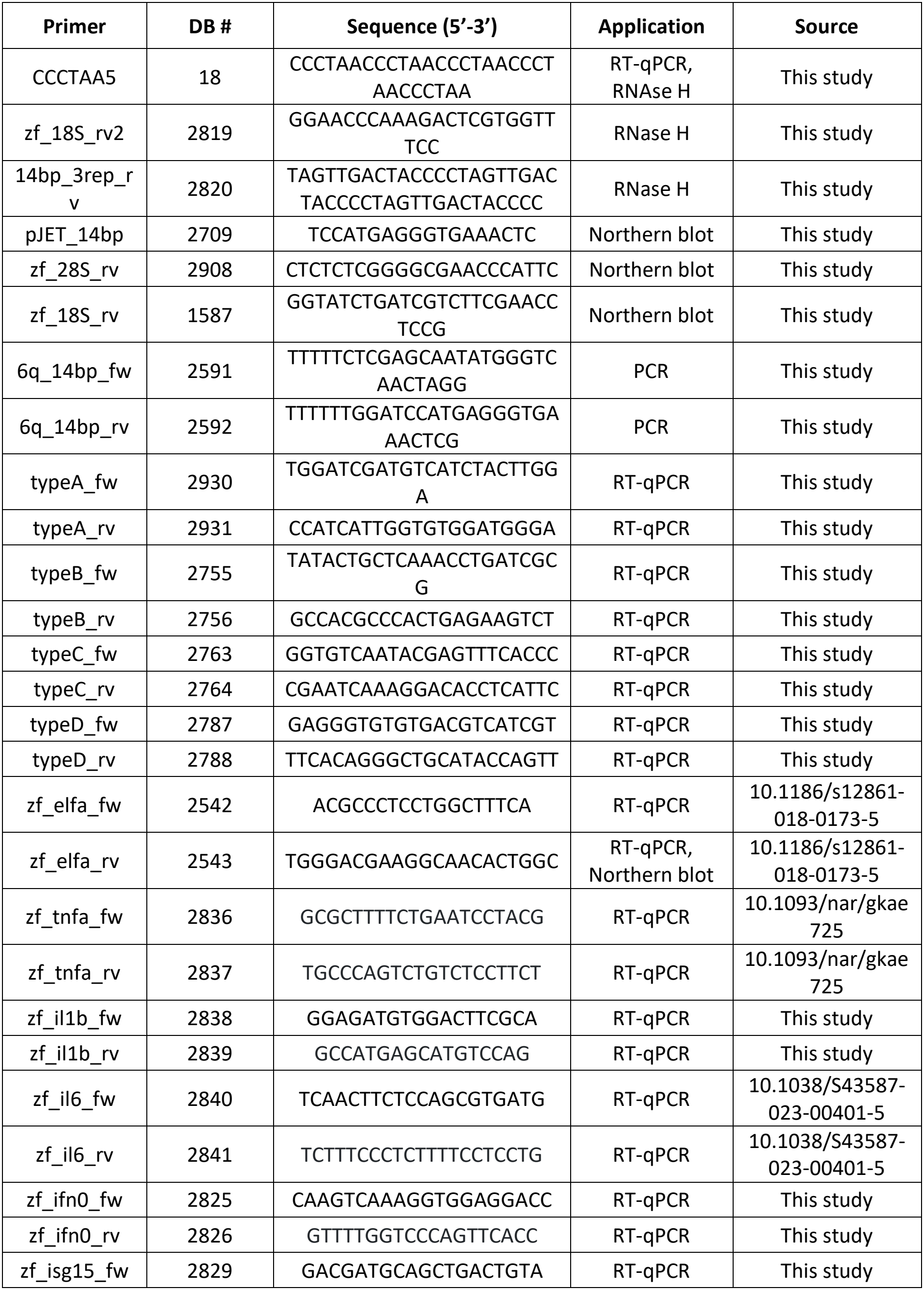
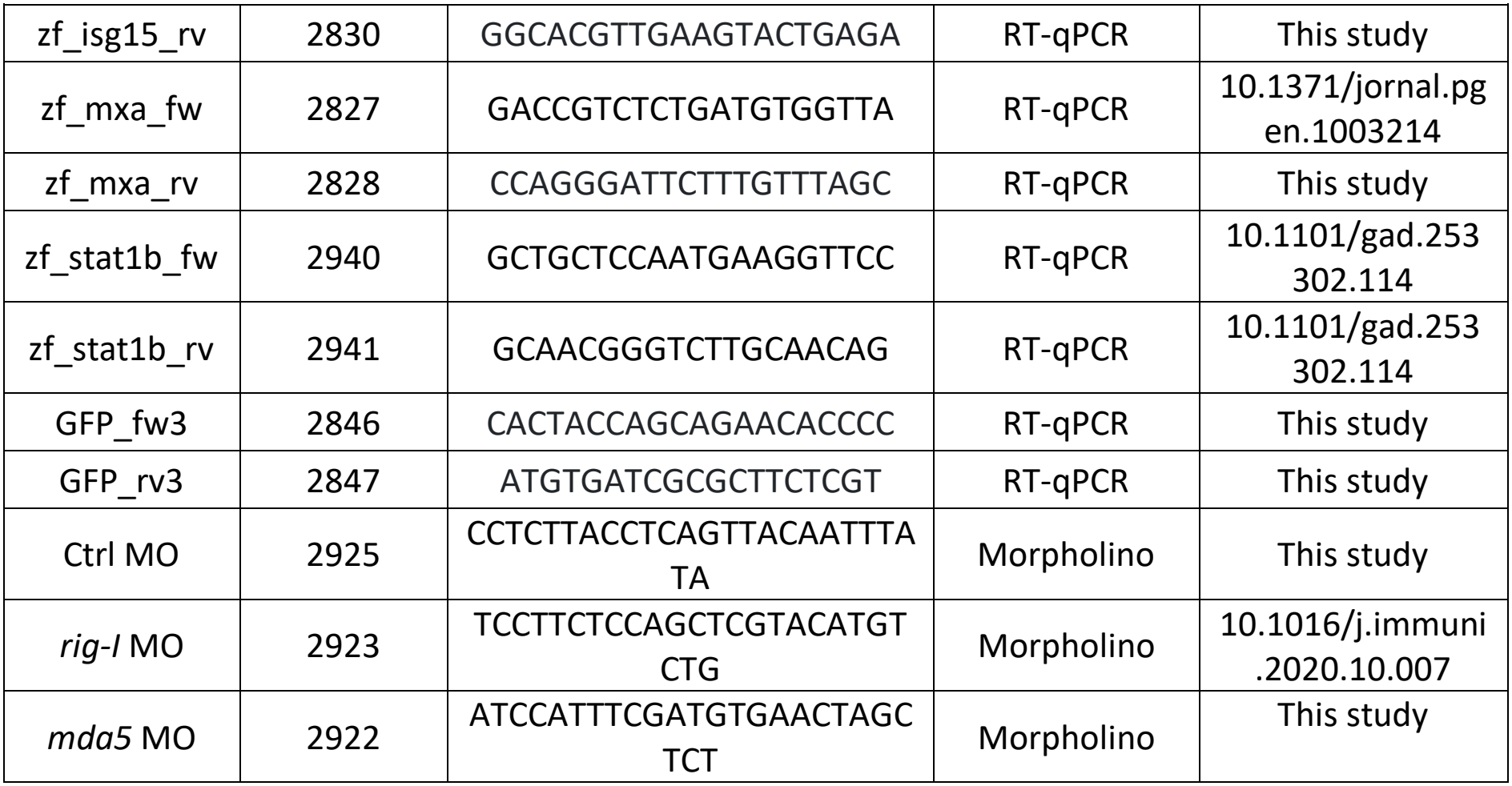
DNA oligonucleotides and morpholinos used in this study.

**Supplemental Table S2.**
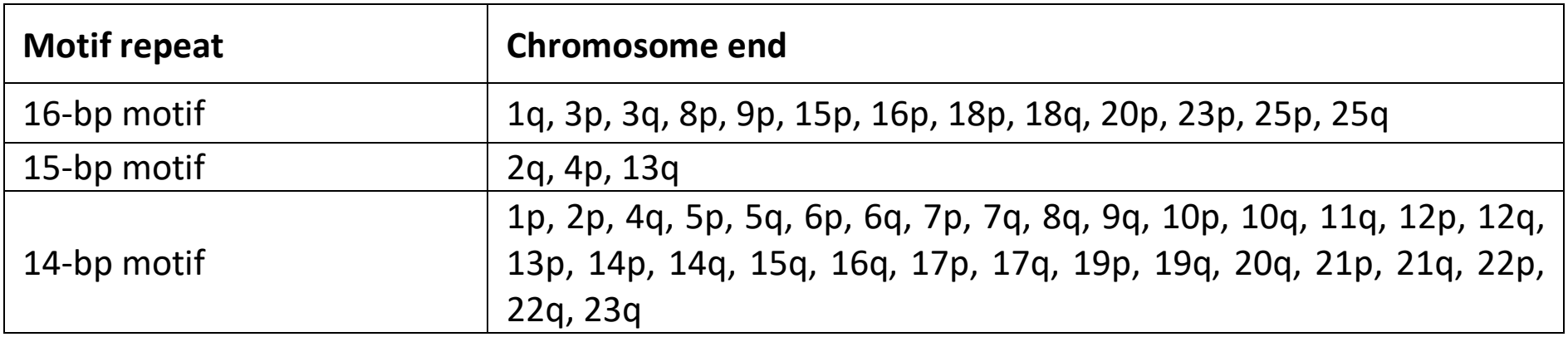
Distribution of 16-, 15-, and 14-bp subtelomeric motifs.

**Supplemental Table S3.** Classification of zebrafish chromosome ends by repeat composition.

| **Chromosome type (%)** | **Chromosome end** |
|---|---|
| Type A (62%) | 1p, 1q, 3p, 4p, 4q, 5q, 6p, 7q, 8p, 8q, 9p, 10q, 11p, 11q, 12q, 13p, 13q, 14q, 15p, 17p, 17q, 18p, 18q, 19p, 21p, 21q, 22q, 23q, 24p, 25p, 25q |
| Type B (4%) | 5p, 24q |
| Type C (24%) | 2p, 3q, 6q, 7p, 9q, 10p, 12p, 14p, 15q, 16p, 16q, 23p |
| Type D (4%) | 19q, 20q |
| Type B+C (4%) | 20p, 22p |
| Type B+D (2%) | 2q |

**Supplemental Table S4.**
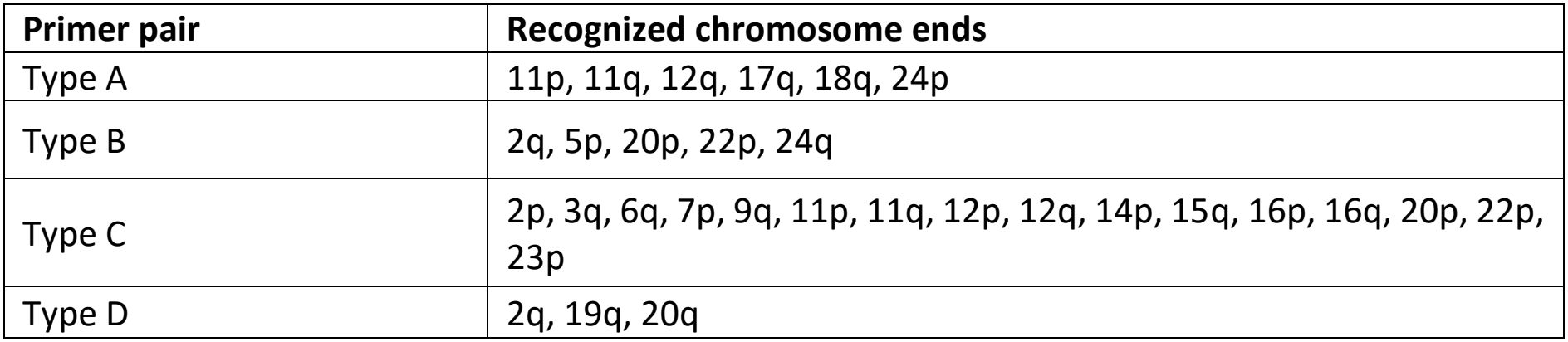
Chromosome ends targeted by each TERRA RT-qPCR primer pair.

| **Primer pair** | **Recognized chromosome ends** |
|---|---|
| Type A | 11p, 11q, 12q, 17q, 18q, 24p |
| Type B | 2q, 5p, 20p, 22p, 24q |
| Type C | 2p, 3q, 6q, 7p, 9q, 11p, 11q, 12p, 12q, 14p, 15q, 16p, 16q, 20p, 22p, 23p |
| Type D | 2q, 19q, 20q |

**Supplemental Table S5. Statistical tests and associated *p*-values for figure panels.** The table lists the statistical tests, comparisons, and corresponding *p*-values by figure panel and is provided as a separate Excel file (.xlsx).

